# PathwayCCA: Jointly Linking Multiomic Alterations in Cancer to Pathway Dysregulation

**DOI:** 10.64898/2026.12.01.770370

**Authors:** Yuqi Zhang, Sara Geraghty, Yaojie Hu, Mona Singh

## Abstract

**Motivation:** Cancer genomes accumulate diverse somatic alterations, including mutations, copy number aberrations, and DNA methylation changes, that jointly dysregulate biological pathways. While methods such as gene set enrichment analysis can be applied to relate individual genomic events to pathway-level expression changes, the same pathway can be dysregulated by different alterations across tumors or by multiple alterations within the same tumor. It remains challenging to determine whether a given set of alterations is jointly associated with pathway-level expression changes, limiting our ability to characterize how diverse somatic events converge on common biological programs.

**Results:** To address this gap, we introduce PathwayCCA, a framework that combines group-specific regularized canonical correlation analysis, a sampling-based significance test, and canonical-loading visualizations. Group-specific penalties enable the detection of alteration-associated signal while preventing covariates with broad effects on the data, such as cancer subtype, from dominating the identified associations; the significance test limits spurious associations in high-dimensional settings; and the visualizations identify the alterations and pathway genes underlying each association. We apply PathwayCCA to uncover pathway-expression programs jointly associated with combinations of somatic alterations, including multiple alteration types affecting the same driver and alterations spanning multiple cancer drivers. In simulations, PathwayCCA more accurately identifies true associations than methods that test alterations individually. Applied to breast cancer data, PathwayCCA identifies associations between sets of genomic alterations and pathway expression that are reproduced across independent cohorts and are consistent with known cancer biology.

**Availability:** The code is available open source at https://github.com/Singh-Lab/PathwayCCA

## 1. Introduction

Cancer is fundamentally a disease of the genome, arising from the accumulation of genetic and epigenetic alterations that disrupt regulatory programs controlling cell growth and division [1, 2, 3]. Common classes of alterations include somatic mutations, copy number alterations (CNAs), and DNA methylation changes. The effects of these molecular events typically propagate through molecular networks and have widespread consequences for the expression of downstream genes and pathways, ultimately shaping cancer phenotypes.

Large-scale cancer genomics initiatives such as The Cancer Genome Atlas (TCGA) [4] provide an unprecedented opportunity to study how somatic alterations rewire transcriptional programs in cancer. TCGA and related efforts have generated matched multiomic data across thousands of tumors from diverse cancer types, enabling joint analysis of genetic alterations, epigenetic modifications, and gene expression. However, the high dimensionality and complexity of these datasets pose substantial statistical challenges: expression levels across thousands of genes are often highly correlated, alterations span multiple molecular modalities and may have overlapping or opposing effects, and measurements are noisy. Consequently, statistical methods linking somatic alterations to transcriptional changes must handle high-dimensional, structured, and heterogeneous data.

While there are highly effective frameworks for linking alterations to changes in the expression of individual genes [5], treating each putative target gene independently does not account for the organization of genes into pathways with coordinated gene expression. In cancer, pathways such as cell cycle, the PI3K signaling cascade, and RAS signaling are well-known to be dysregulated through multiple, distinct genomic alterations [3]. Importantly, no single alteration need account for the full pathway-level signal: different tumors may perturb the same pathway through different genomic events, while multiple alterations within the same tumor may jointly be associated with a coordinated transcriptional state. Analyzing each alteration separately can therefore dilute a common pathway-level relationship into several weaker associations or fail to detect the relationship altogether. To obtain a more robust and holistic view of tumor biology, it is therefore important to learn joint associations between multiple types of alterations and changes in pathway expression. The resulting problem is inherently multivariate on both sides, requiring methods that can relate patterns of genomic alterations to coordinated patterns of expression across pathway genes.

Existing statistical approaches for relating genomic alterations to pathway dysregulation have notable limitations. Traditional gene set enrichment analysis (GSEA) methods typically rank genes according to univariate associations with a phenotype or alteration and then test whether genes from a pathway are enriched near the extremes of that ranking [6, 7]. Such methods do not directly test multivariate associations between multiple genomic alterations and the coordinated expression of pathway genes. Instead, each alteration is typically analyzed separately, preventing direct assessment of the joint association of multiple genomic events with pathway-level expression. Moreover, reducing pathway activity to a single summary score can obscure heterogeneous responses within a pathway, including subsets of genes that contribute differently or in opposing directions. These limitations motivate the need for a multivariate framework capable of relating sets of alterations to coordinated pathway-level dysregulation.

Here we introduce PathwayCCA, a multivariate framework based on canonical correlation analysis (CCA) [8] that identifies statistically significant joint associations between genomic alterations in driver genes (i.e., mutations, copy number aberrations, and methylation changes) and the coordinated dysregulation of specific pathways. Because covariates such as cancer subtype often explain a substantial proportion of gene expression variation and are also associated with the distribution of genomic alterations, with different subtypes exhibiting distinct mutation frequencies and copy number profiles [4], these covariates must be incorporated into the analysis. However, their associations with gene expression can be large, and thus these covariates may dominate the estimated multivariate relationship and obscure alteration-associated signal. To address this issue, PathwayCCA adapts a generalized regularized CCA framework [9] to implement group-specific regularized CCA (GS-RCCA), applying separate ridge penalties to genomic alterations and subtype covariates, with a hyperparameter-tuning scheme to select their values. PathwayCCA further introduces a new background-calibrated resampling test for significance assessment in high-dimensional settings, and adapts correlation-circle plots [10] to visualize significant associations, revealing the direction and strength of individual feature contributions to the multivariate association.

We benchmark PathwayCCA in simulations and find that it accurately recovers pathway-level associations, particularly compared with approaches considering only a single alteration at a time. A key strength of our evaluation is the use of a simulation framework informed by real data that incorporates an empirical noise model and subtype-dependent mutation probabilities derived directly from The Cancer Genome Atlas (TCGA) breast cancer data. The simulation preserves realistic gene-gene correlation structure and the confounding associated with clinical subtypes.

We evaluate PathwayCCA’s ability to uncover the joint effects of both multiomic alterations involving a single driver gene as well as alterations spanning multiple driver genes simultaneously. We also apply PathwayCCA to TCGA [4] and METABRIC [11] breast cancer datasets and observe substantial concordance between the associations identified in these two independent cohorts, including associations that implicate cancer-relevant pathways linked to driver alterations. Overall, PathwayCCA offers a general framework for uncovering and interpreting joint associations between multiomic alterations and pathway dysregulation in cancer.

### 1.1 Methodological contributions of PathwayCCA

To our knowledge, CCA has not previously been used to test joint associations between sets of somatic alterations and expression profiles of given pathways. To enable this, we introduce two key methodological advances.

#### (1) A new significance test for CCA in high dimensions

Classical significance tests for CCA, such as those based on Wilks’ lambda [12], rely on distributional assumptions such as multivariate normality that are poorly suited to cancer genomic data, and their standard null distributions do not directly apply to regularized CCA. Permutation-based significance tests [13, 14] avoid these parametric assumptions by disrupting the correspondence between the two data views by shuffling one of the input matrices. However, conventional permutation tests also disrupt the alignment of patient-level structure across the two data views, including structure associated with tumor subtype, tumor purity, broad transcriptional programs, and technical factors. The resulting null distribution therefore tests whether the alteration and expression matrices are associated at all, relative to a null background in which the alignment of shared patient-level structure across the two views has been removed by permutation. Our resampling-based hypothesis test, instead asks a more biologically targeted question: is the association between a set of driver alterations and a particular pathway stronger than the associations expected for random gene sets of the same size under the existing genomic and transcriptomic structure of the cohort? This reframing shifts the focus from detecting any alteration–expression association, which may reflect widespread background structure, to identifying pathways whose associations with driver alterations are unusually strong relative to that background.

#### (2) Group-specific regularized CCA to limit the influence of confounders

Covariates such as cancer subtype often explain a large proportion of gene expression variation and therefore must be included in any integrative analysis. Including subtype indicators in CCA is straightforward, but doing so introduces a well-known challenge: the solution to the resulting CCA problem might be dominated by subtype structure rather than by the genomic alterations of interest. To address this, GS-RCCA allows separate ridge penalties for genomic alterations and subtype covariates, enabling stronger regularization of subtype effects while retaining alteration-associated signal. To select appropriate regularization parameters, we further propose a data-driven tuning strategy based on cross-validation and Pareto-frontier selection. This allows the model to retain covariate information while preventing it from dominating the learned association, enabling PathwayCCA to prioritize biologically meaningful alteration–pathway relationships.

##### Relationship to previous work

CCA has previously been applied to multimodal genomic datasets for purposes such as linking gene expression to histological features in cancer [15], and integrating single-cell genomics [16]. However, these applications primarily focus on integrating datasets with known relationships, rather than testing alteration-pathway associations. Sparse CCA has been used to identify correlated genomic features, including CNA-associated expression modules and joint relationships among CNA, methylation, and expression data [14, 17, 18, 19], and to infer gene networks and modules from expression data [20]. In contrast, PathwayCCA uses CCA to uncover associations between multiomic alterations and the expression profiles of predefined biological pathways.

Previous methodological work has developed generalized regularized CCA frameworks that allow structured penalties on canonical coefficients, including partially regularized and group-regularized CCA, and applied these methods to neuroimaging data [9]. PathwayCCA adapts this framework to differentially regularize genomic alterations and subtype covariates, with a tailored hyperparameter-selection strategy to limit the influence of subtype-associated variation on the identified associations.

There is also substantial literature on the distinct but related question of how mutations, CNAs, and even germline variation propagate through protein-protein networks to alter the activity of genes (e.g., [21, 22, 23, 24, 25]). Related approaches integrate genomic and transcriptomic data with curated pathway interactions to infer patient-specific molecular activities [26, 27]. Regression-based approaches also identify candidate pathway drivers by predicting expression-derived pathway activity from mutations and CNAs [28]. Unlike these approaches, we do not infer driver genes or pathways or model network propagation. Instead, we take a complementary statistical perspective: we quantify and test joint associations between specified sets of alterations affecting driver genes and the expression profiles of predefined pathways, while incorporating covariates through group-specific regularization.

## 2. Methodology

### 2.1 Overview of the PathwayCCA framework

Given somatic alterations, gene expression data, and a pathway of interest, *h*, PathwayCCA tests whether these alterations are jointly associated with collective expression changes in the genes comprising pathway *h*. We construct an input matrix *X* encoding the somatic alterations observed in each sample and covariates of interest, and an input matrix *Y* encoding the expression levels of genes in pathway *h* (Section 2.2). Standard CCA identifies linear combinations (also known as *canonical weights*) of the columns of *X* (which correspond to specific alterations) and columns of *Y* (which correspond to expression levels for genes in pathway *h*) such that the linearly transformed variables (also known as *canonical variates*) achieve maximal Pearson correlation (Fig 1A, see also Section 2.3.1). Each successive pair of canonical variates captures distinct, orthogonal modes of association. In practice, to reduce potential overfitting and improve the numerical stability of the procedure, we use L2-regularized CCA [29]. In settings where structured confounders (e.g., cancer subtype indicators) are incorporated into the alteration matrix, uniform regularization may lead canonical components to be dominated by confounding structure. To address this, stronger penalties are imposed on designated confounding variables while allowing weaker regularization on alteration features of primary interest. This differential penalization mitigates the influence of structured confounders without removing them from the model, thereby preserving interpretable driver–pathway associations. To determine appropriate regularization strengths, PathwayCCA performs a grid search in cross-validation over candidate parameter values and the final parameters are selected using a Pareto frontier criterion that balances multiple performance objectives (Figure 1B and Section 2.5.1). To address the overfitting that even regularized CCA can exhibit in high-dimensional or noisy settings, we introduce a resampling-based hypothesis testing procedure (Figure 1C, Section 2.4). Finally, for pathways exhibiting significant associations, we adapt classical CCA correlation circle plots [10, 30] to visualize the relationship between specific genomic alterations and pathway genes, and reveal the direction and relative magnitude of driver-pathway relationships (Figure 1D, Section 2.5).

**Figure 1.**
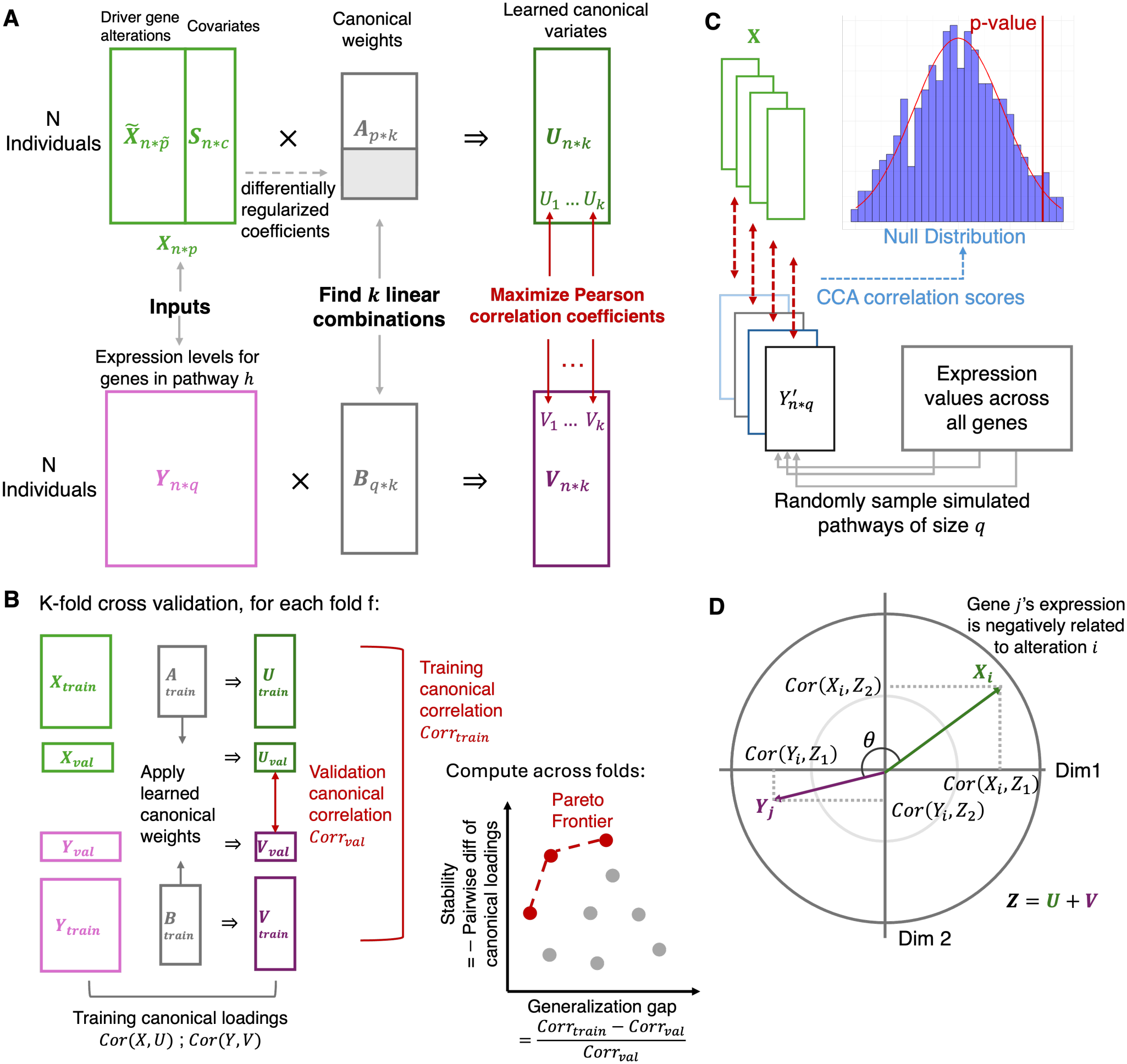
Overview of the PathwayCCA framework. (A) PathwayCCA identifies associations between genomic alterations in cancer and the expression of genes in a given pathway. It uses canonical correlation analysis (CCA) to find linear combinations of alteration features and expression features that are maximally correlated subject to regularization. PathwayCCA applies different levels of regularization to the canonical weights, which can enforce stronger penalties on covariates such as cancer subtypes. (B) The regularization parameters *λ*_*x*_ and *λ*_*y*_ are explored over a grid, while *λ*_*S*_ is fixed to *λ*_*x*_ *\** 10^3^ to impose stronger regularization on subtype covariates. PathwayCCA utilizes a cross-validation scheme to select regularization parameters, measuring the generalization gap on a left-out validation portion of the input data and the stability of learned training models. The Pareto frontier (red) identifies parameter settings for which no other setting on the grid yields a smaller generalization gap without reducing model stability, or greater stability without increasing the gap. Among the pairs in the Pareto set, we select the pair with the best average score across the two objectives. (C) To assess statistical significance, PathwayCCA performs a sampling-based hypothesis test by generating background test statistics of the given driver alterations and identically-sized hypothetical pathways comprised of randomly sampled genes and their expression values. The observed CCA statistic is compared to the distribution of background statistics to obtain an empirical *p*-value. (D) Alteration and gene expression features are visualized using a CCA correlation circle plot, where vector directions encode correlations with the canonical variates and angles between vectors reflect relationships among features in the plotted space of the first two canonical variates.

### 2.2. Input data matrix construction

If there are a total of 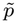 somatic mutations, CNAs, and DNA methylation changes considered in one or more selected driver genes across *n* tumor samples, we represent these alterations by a matrix 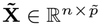 where 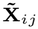 denotes the value of the *j*-th molecular feature for sample *i*.

Cancer subtypes, or other covariates of interest, can be incorporated into the input as additional columns. Let **S** ∈ ℝ^*n×c*^ denote these covariates (i.e., **S**_*ij*_ denotes the value of the *j*-th covariate in sample *i*). The augmented input matrix used in the group-specific regularized CCA model is then defined as 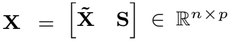, where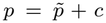. We note that in the case of cancer subtypes, **S**_*ij*_ is a binary value indicating whether sample *i* is of cancer subtype *j*; in this case, the number of covariates *c* is one less than the number of subtypes, as the final subtype feature is removed to avoid linear dependency, as is standard practice.

For a biological pathway *h* with *q* genes, we define the expression matrix **Y**^(*h*)^ ∈ ℝ^*n×q*^, where 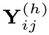 is the gene expression value of the *j*-th pathway gene in sample *i*. Together, the pair (**X, Y**^(*h*)^) constitutes the input to the GS-RCCA model in PathwayCCA.

In our application, the data for the input matrices are derived from values given by TCGA [4] or METABRIC [11]. Each alteration feature in **X** is represented at the gene level. Mutation features consist of the number of nonsynonymous mutations in the encompassing gene in the given sample. Each CNA feature is represented by the log-transformed CNA value. Each methylation feature is represented by the log-transformed methylation level (the *M*-value). All gene expression values are counts per million (CPM) with quantile normalization. Data processing details are described in Appendix A. All features are centered to have zero mean across samples.

### 2.3. Group-specific regularized canonical correlation analysis

Before describing our GS-RCCA procedure and its parameter-tuning scheme, to provide the necessary context we first briefly review CCA and its regularized version.

#### 2.3.1. review of canonical correlation analysis

Given column-centered data matrices **X** ∈ ℝ^*n×p*^ and **Y** ∈ ℝ^*n×q*^, CCA seeks vectors **a**_*i*_ ∈ ℝ^*p*^, **b**_*i*_ ∈ ℝ^*q*^ so as to maximize the Pearson correlation between the corresponding canonical variates:

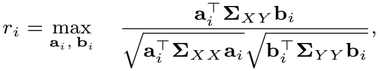

where *r*_*i*_ is the *i*th canonical correlation. For *i >* 1, the canonical variates **Xa**_*i*_ and **Yb**_*i*_ are additionally constrained to be orthogonal to the previously identified canonical variates, so that each successive pair captures a distinct mode of association between **X** and **Y**. In high-dimensional settings, classical CCA can overfit or become numerically unstable. We therefore use regularized CCA (RCCA), which adds L2 penalties [10]. Here RCCA seeks vectors **a**_*i*_ ∈ ℝ^*p*^, **b**_*i*_ ∈ ℝ^*q*^ such that:

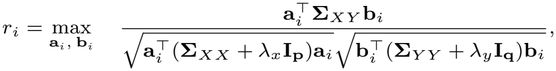

where *λ*_*x*_, *λ*_*y*_ ≥ 0 are regularization hyperparameters. In matrix form, RCCA seeks matrices **A** ∈ ℝ^*p×k*^ and **B** ∈ ℝ^*q×k*^, *k* = min(*p, q*), that optimize:

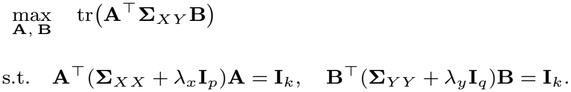

The canonical variates are encapsulated in **U** = **XA** and **V** = **YB**. RCCA admits a closed form solution [29] and for completeness the solution is shown in Appendix B.

#### 2.3.2. Incorporating group-specific regularization within CCA

GS-RCCA modifies RCCA by applying different regularization strengths to genomic alterations and subtype covariates. With 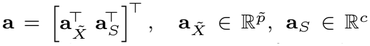, the canonical weight vector **a** ∈ ℝ^*p*^ can be partitioned accordingly as,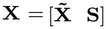. Specifically, we introduce two regularization parameters for **X**: *λ*_*x*_ for alteration features and *λ*_*s*_ for covariates, where typically *λ*_*s*_ *> λ*_*x*_. For **Y**, we keep the same *λ*_*y*_ for all gene expression variables. Let

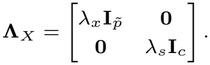

GS-RCCA then seeks matrices **A** ∈ ℝ^*p×k*^ and **B** ∈ ℝ^*q×k*^, with *k* = min(*p, q*), that solve

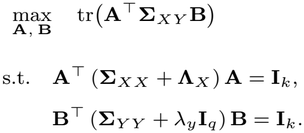

This formulation preserves the standard RCCA structure while allowing covariate features to be more strongly penalized. Intuitively, larger values of *λ*_*s*_ shrink the coefficients of **a**_*S*_, thereby discouraging the canonical components from being driven primarily by subtype or other covariate effects.

The resulting optimization problem can be solved using the same analytical procedure as RCCA after replacing *λ*_*x*_**I**_*p*_ with the block regularization matrix **Λ**_*X*_. Details of the solution are provided in Appendix B.3.

For a given set of tumor samples, PathwayCCA constructs the input alteration matrix **X**, and for each pathway *h*, it then in turn constructs the expression matrix **Y**^(*h*)^ and applies GS-RCCA(**X, Y**^(*h*)^; *λ*_*x*_, *λ*_*s*_, *λ*_*y*_). The regularization parameters *λ*_*x*_, *λ*_*s*_ and *λ*_*y*_ are chosen for each pathway using a tuning scheme described in Section 2.5.1.

### 2.4. PathwayCCA significance determination

Similar to previous CCA significance testing approaches [13], we define a test statistic 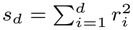, which measures the cumulative squared canonical correlation of the first *d* canonical variates. To assess statistical significance for pathway *h*, we construct an empirical null distribution by randomly resampling gene sets of the same size as *h* from the full set of genes with available expression measurements. Specifically, we propose the following gene set resampling test:

1. If pathway *h* contains *q* genes, generate *z* random gene sets of size *q* and construct their expression matrices 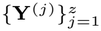 by sampling genes without replacement from the full set of genes for which we have expression data.
2. For each random gene set (i.e., pathway) *h*_(*j*)_, apply the group-specific regularized canonical correlation procedure GS-RCCA(**X, Y**^(*j*)^; *λ*_*x*_, *λ*_*s*_, *λ*_*y*_). Let *r*_(*j*),*i*_ denote the *i*-th canonical correlation of random pathway *h*_(*j*)_ found by this procedure.
3. For each random pathway *h*_(*j*)_, compute 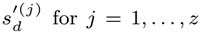 where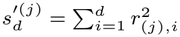. Similarly, let *s*_*d,h*_ be the test statistic for pathway *h*. Compute the pathway-specific empirical *p*-value as

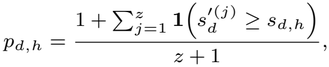

where **1**(·) denotes the indicator function. This empirical *p*-value represents the proportion of random gene sets whose test statistic 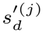 is at least as large as the observed statistic *s*_*d,h*_, with the addition of 1 in both numerator and denominator to avoid zero *p*-values.

We use *p*_1,*h*_, the p-value for the first canonical variate, as the overall significance of the association between the alterations of **X** and pathway *h*.

Since we are considering whether expression changes in multiple pathways are associated with a set of genomic alterations, we additionally perform multiple hypothesis correction via the Benjamini–Hochberg (BH) procedure [31].

### 2.5. PathwayCCA model interpretation

To interpret and visualize the contribution of individual features to the canonical correlation structure, we employ a correlation circle plot [30]. Define the symmetric canonical variate as **Z** = **U** + **V**, obtained by summing the canonical variate matrices for the two data views. Each alteration feature *X*_*i*_ and each gene feature *Y*_*j*_ is represented by its correlations with the first two columns of **Z**, denoted as *Z*_1_ and *Z*_2_, respectively:

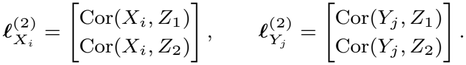

These loading vectors are the canonical loadings used in the correlation circle plot (Figure 1D). Features pointing in similar directions have similar patterns of association with the joint canonical dimensions, whereas features pointing in opposite directions have opposing association patterns. The length of each vector reflects the strength of the feature’s overall correlation with the first two joint canonical dimensions.

We also identify features that contribute most strongly to the canonical structure using the *full* symmetric latent loading vectors across all learned canonical dimensions. Specifically, for each alteration feature *X*_*i*_ and gene feature *Y*_*j*_, we compute their *k*-dimensional loading vectors 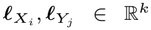, and define feature importance by their Euclidean norms 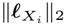 and 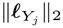. To quantify the relationship between alteration *X*_*i*_ and gene expression *Y*_*j*_, we compute the cosine similarity between 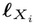 and 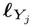, which corresponds to the cosine of the angle between these vectors. Geometrically, this measures the alignment of their contributions across canonical dimensions, independent of their overall magnitude. Features that participate in the same canonical correlation structure will exhibit similar loading patterns across dimensions, resulting in a small angle (high cosine similarity) between their canonical loading vectors. Additional details are given in Appendix D.

#### 2.5.1. Regularization parameter tuning via Pareto frontier

A full description of how the regularization parameters are chosen is provided in Appendix C. Briefly, GS-RCCA has three penalties: *λ*_*x*_ for alteration features, *λ*_*s*_ for subtype covariates, and *λ*_*y*_ for pathway expression. To strongly constrain the contribution of the covariates, the covariate penalty is set proportionally to the alteration penalty as *λ*_*s*_ = 1000*λ*_*x*_. We tune the alteration penalty *λ*_*x*_ and pathway penalty *λ*_*y*_ using a two–dimensional parameter grid whose scale is determined by the dimensions of the input data. Candidate parameters are evaluated by cross-validation using two criteria: (i) the generalization gap between training and testing canonical correlations, which measures overfitting; and (ii) the stability of the canonical loading patterns across folds. Stability is quantified by the similarity of loading vectors estimated from different cross-validation splits. Because these objectives may conflict, we identify the Pareto frontier among all candidate parameter pairs and select the final configuration that provides the best trade-off between generalization and stability. In practice, we partition the samples into three folds and fit GS-RCCA independently within each fold for every candidate pair of regularization parameters. Within each fold, we evaluate the generalization gap between training and testing canonical correlations, while stability is assessed by comparing canonical loading vectors across the folds. After selecting regularization parameters using the Pareto-frontier procedure, we refit GS-RCCA on the full dataset using the selected values.

### 2.6. Simulation framework to evaluate PathwayCCA

#### 2.6.1. Simulation design

We designed simulations to test whether a method can detect a pathway that responds to a driver alteration in the presence of two sources of confounding in tumor transcriptomes: strong gene–gene co-expression and subtypes that influence both alterations and expression. As alteration status varies by subtype, alterations and pathway expression can be associated even without a direct effect. We first construct a background cohort in which expression has no direct dependence on alterations once subtype is accounted for. We additionally fix a set of genes to be within a hypothetical pathway of interest. In each benchmark iteration, we sample patients from this cohort and create a paired signal-present dataset by adding alteration-driven effects to selected pathway genes in the same patients. Because the paired datasets share the same patients, alterations, subtype structure, and background expression, differences in method scores isolate the response to the injected alteration-driven signal. Full simulation details are given in Appendix E.1, and briefly outlined below.

##### Background cohort

The background cohort contains *N* = 1,000 samples and *g* = 10,000 genes. Samples are assigned to one of three artificial cancer subtypes with unequal frequencies to mimic the class imbalance commonly observed in TCGA breast cancer (BRCA) cohorts (i.e., the predominance of luminal subtypes over basal subtypes). Mutation status for a driver gene is generated using subtype-dependent mutation probabilities, and its corresponding copy number alteration (CNA) value is then sampled conditionally on mutation status from separate empirical CNA distributions for mutated and non-mutated samples derived from the BRCA data.

Background expression values contain correlated background noise *E*^noise^ and subtype-driven effects *E*^subtype^. For sample *i*, we define 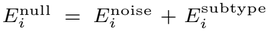, where each term is a *g* dimensional vector. The noise component 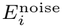 is drawn from a multivariate normal distribution 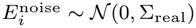, where Σ_real_ is an empirical covariance matrix estimated from quantile-normalized log_2_ CPM TCGA BRCA gene expression data, which models the pervasive background co-expression structure that is a defining feature of real tumor transcriptomes. We consider one implanted pathway at a time. To vary the strength of within-pathway co-expression, we adjust the correlation structure for genes within the pathway towards low, medium, or high target correlation and project the resulting matrix to the nearest positive semidefinite matrix (see Appendix E.1). This construction retains much of the empirical co-expression structure while allowing controlled variation in pathway correlation.

Subtype-driven expression shifts *E*^subtype^ introduce structured confounding by allowing a subset of genes to exhibit subtype-specific expression changes. We randomly select 20% of pathway genes in subtype A for upregulation and independently select 20% of pathway genes in subtype B for downregulation, with no subtype-driven shifts applied in subtype C.. Non-pathway genes receive the same treatment at a lower rate (5%); shift magnitudes are drawn independently for each gene from a Gamma distribution. The higher rate within the pathway enriches the tested pathway for subtype-associated expression changes relative to a random gene set. As subtype also influences mutation frequencies, alterations and pathway expression can be associated even in the null cohort, reflecting the shared dependence of mutation and expression patterns on cancer subtype.

##### Alteration effects

After patients are sampled, the alteration-driven effect in patient *i* on gene *j* is defined as 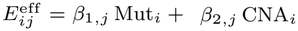, where Mut_*i*_ and CNA_*i*_ are the driver’s mutation status and CNA value, respectively, in patient *i*. Coefficient magnitudes are sampled from a gamma distribution. To model up- or downregulation, each gene is randomly assigned a sign that is shared by its mutation and CNA coefficients. Coefficients are nonzero for 20% of pathway genes and for 5% of non-pathway genes, because driver alterations also affect genes outside any single pathway and may not affect every gene within a pathway.

##### Final expression assembly

For each sampled patient *i* and gene *j*, the paired null and signal-present expression values are

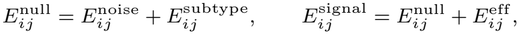

so the two datasets share the same background and differ only in the alteration-driven component. The null hypothesis is therefore that there is no alteration effect beyond what the subtype explains.

#### 2.6.2. Benchmark procedure

We consider 12 hypothetical pathway testing scenarios (4 pathway sizes ∈ {50, 100, 150, 200}, each with 3 levels of pathway-specific gene expression correlation levels that guides the noise correlation level ∈ {Low, Medium, High}).

Because sampling from a 10,000-dimensional multivariate normal is computationally costly, for each of the 12 scenarios, the background cohort is generated once and reused across 800 iterations. Holding the background fixed also keeps the subtype structure and co-expression identical across iterations, so differences in performance reflect variation in the alteration-driven signal rather than in the background. In each iteration, we:

1. Randomly sample 700 of the 1,000 patients with replacement, retaining their alterations and background expression to form the null dataset. Select the pathway and non-pathway genes that will receive alteration-driven effects, and sample their effect coefficients as described above.
2. Add these effects to the same patients to form the paired signal-present dataset.
3. Apply each method to both datasets and record the tested pathway’s BH-adjusted *p*-value.

Within each scenario, iterations share the same background cohort but vary in the sampled patients, the genes receiving alteration-driven effects, and the effect coefficients. Thus, the benchmark assesses performance across patient subsets and signal realizations conditional on a fixed background cohort, rather than across independently generated cohorts.

To evaluate how well each method distinguishes signal-present from null datasets, we transform the adjusted *p*-values to scores using score = − log_10_(*p*_adj_). For each scenario and method, we treat the 800 signal-present scores as positives and the 800 null scores as negatives and summarize performance using the area under the precision–recall curve (PR-AUC). With balanced classes, a random ranking has a baseline PR-AUC of 0.5.

### 2.7. Baseline methods for simulation benchmarking

To benchmark PathwayCCA, we use three baselines. First, a limma–fgsea workflow tests each alteration separately: genes are ranked by alteration-associated differential expression statistics [32], pathway enrichment is assessed using GSEA [6], and pathway *p*-values are combined across alterations using Fisher’s method. Two regularized CCA baselines either apply the same regularization strength to subtype indicators and alteration features or omit subtype indicators entirely. Detailed descriptions of the GSEA workflow and the CCA baseline models are provided in Appendix E.2 and Appendix E.3, respectively.

## 3. Results

### 3.1. PathwayCCA uncovers alteration–pathway associations in simulated data

We first evaluate PathwayCCA on simulated data (Sections 2.6.1 and 2.6.2), while varying simulated pathway size and intra-pathway gene expression correlation. We compare PathwayCCA with GSEA and the two CCA baselines described in Methods.

#### PathwayCCA outperforms baseline methods in uncovering joint alteration-pathway relationships

We summarize performance across the 12 simulation scenarios by pathway size, averaging over within-pathway noise correlation levels (Figure 2A, left), and by noise correlation level, averaging over pathway sizes (Figure 2A, right). Across simulation conditions, PathwayCCA more accurately distinguishes signal-present from null datasets than GSEA or either CCA baseline, as measured by mean area under the precision-recall curve (PR-AUC). These results support the benefit of group-specific regularization in limiting the dominance of subtype structure. The variant omitting subtype covariates also performs well, suggesting that the resampling-based test provides some robustness to subtype-associated background structure; nevertheless, including subtype with differential regularization further improves discrimination. While Figure 2A summarizes average performance, PathwayCCA performs well in all 12 simulation scenarios, with its advantage over the baselines increasing at higher within-pathway co-expression levels. (Figure S1).

**Figure 2.**
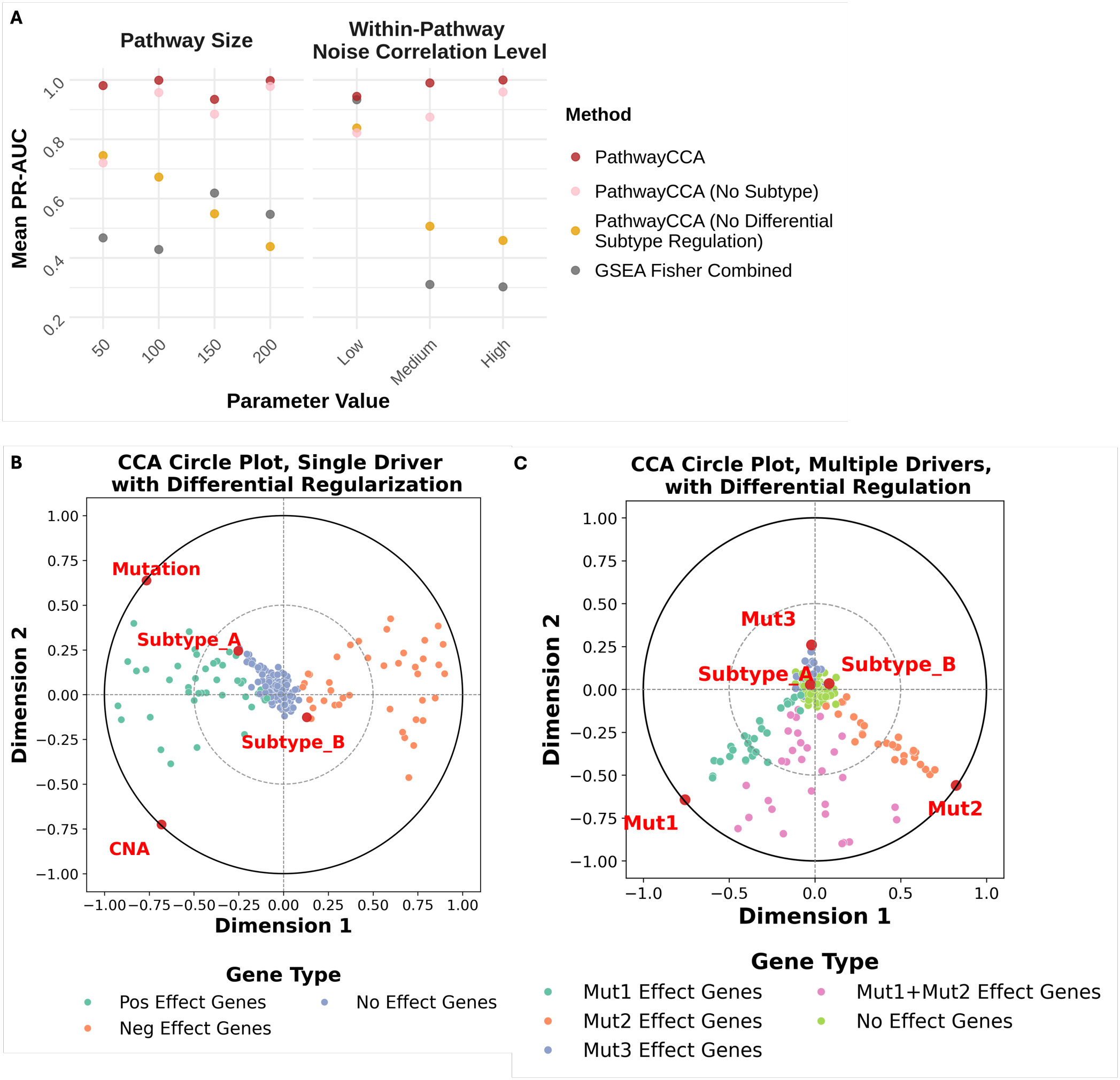
PathwayCCA performance on simulated data. (A) Performance benchmark of PathwayCCA on simulated multiomic data. Mean PR-AUC scores summarized by pathway size (left) and within-pathway correlation level (right), averaging over the other parameter. Dots represent mean PR-AUC scores for PathwayCCA (dark red) compared with PathwayCCA (No Subtype) (pink), PathwayCCA (No Differential Subtype Regularization) (orange), and GSEA with Fisher’s method *p*-value integration (gray). (B) PathwayCCA variable correlation circle plot for a single cancer driver gene simulation. Canonical loadings of driver gene mutation, CNA and cancer subtype features (red) and the expression of individual genes are projected onto the first two symmetric canonical axes, with stronger regularization on subtype indicators than on alteration features. Genes influenced by genomic alterations align with them according to regulation direction, whereas unaffected genes cluster near the origin. (C) PathwayCCA variable correlation circle plot for a multi-driver simulation, with stronger regularization on subtype indicators than on alteration features. Multiple mutation-specific driver effects are recovered simultaneously. Simulated drivers 1 (Mut1) and 2 (Mut2) have high mutation frequency (20%) while simulated driver 3 (Mut3) has low mutation frequency (5%). Subtype indicators remain near the origin, while genes influenced by different drivers form distinct loading clusters.

#### Circle plots reveal alteration-associated expression patterns

We use CCA correlation circle plots to visualize simulation results and illustrate how PathwayCCA associations can be interpreted (Figure 2B). As an example, we consider a simulation setting with a 200-gene pathway and low intra-pathway correlation, in which 10% of the genes are upregulated by both mutation and CNA, and another 10% are downregulated by them. In the corresponding circle plot, each point represents the two-dimensional loading vector (see Section 2.5) of an original variable, such as a driver mutation, CNA, or gene expression level. Genes with strong alteration effects lie near the perimeter, whereas non-effect genes cluster near the origin. With stronger regularization on subtype indicators than on alteration features, subtype contributes relatively little to the first two canonical dimensions, and the leading canonical dimensions are driven by the alteration features. Without this differential regularization, the model attributes most of the signal to subtype and responsive genes are harder to distinguish from non-responsive ones (Figure S2A). Further, the cosine similarity between each gene’s loading vector and those of the alteration features further recovers the direction of regulation, accurately classifying up- and downregulated genes across scenarios (Figure S2B–D; Appendix D.4).

We next consider a simulation variant in which alterations in multiple distinct driver genes affect pathway expression. We consider an example where simulated driver genes 1 and 2 have higher mutation frequencies (20%) than simulated driver gene 3 (5%). PathwayCCA successfully relates alterations from these multiple driver genes to changes in pathway expression despite simulated subtype effects (Figure 2C). Genes responding to each driver contribute more strongly than non-responsive genes (Figure S3A), including those affected by the low-mutation-frequency driver, demonstrating sensitivity to sparse signals. Removing differential regularization causes subtype structure to dominate the learned association (Figure S3B).

Together, our simulation results demonstrate PathwayCCA’s ability to recover alteration–pathway associations and the directions of simulated expression effects, even in the presence of strong subtype structure. Circle plots reveal how alterations and pathway genes align in canonical space, supporting biological interpretation and hypothesis generation.

### 3.2. Application of PathwayCCA to cancer datasets

We apply PathwayCCA to two independent breast cancer cohorts, TCGA-BRCA and METABRIC, to assess cross-cohort reproducibility, evaluate consistency with known biology, and explore novel alteration–pathway associations.

#### Validation of PathwayCCA across cohorts

We apply PathwayCCA separately to TCGA-BRCA and METABRIC to identify associations between alterations in each of four recurrently altered breast cancer drivers and MSigDB Hallmark pathways [33]. Independently generated pathway *p*-values are highly correlated between cohorts for all four drivers (Figure 3A), suggesting that PathwayCCA yields reproducible gene-pathway associations. In contrast, correlations are low when actual METABRIC results are compared with those computed on size-matched random gene sets, obtained by shuffling gene labels in the METABRIC expression data. Canonical weights learned in TCGA-BRCA transfer effectively to METABRIC: applying these estimated weights to the METABRIC cohort yields correlations between the resulting alteration and expression canonical variates that are substantially higher than in sample-shuffled controls (Figure 3B). This cross-cohort transferability supports the generalizability of PathwayCCA’s learned associations.

**Figure 3.**
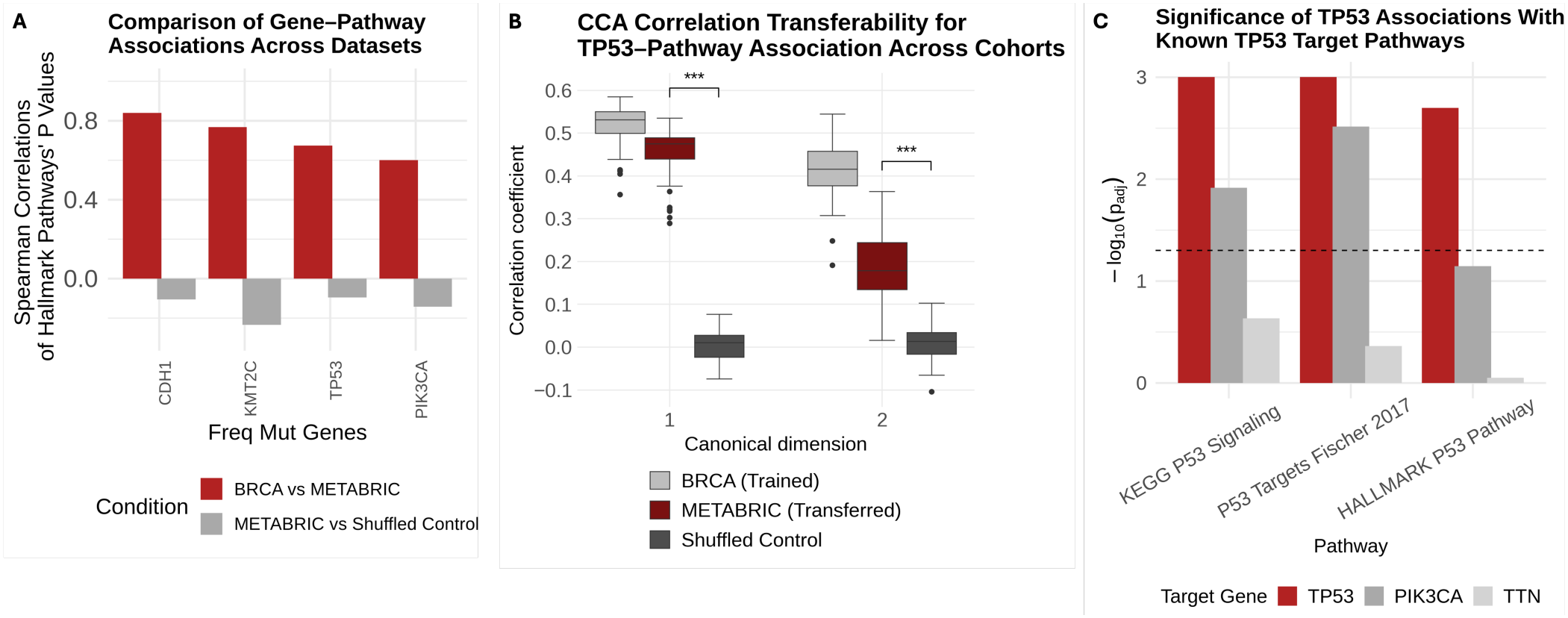
PathwayCCA replicates across cohorts. (A) Cross-cohort reproducibility of PathwayCCA results. Spearman correlations between TCGA-BRCA and METABRIC pathway-level *p*-values for selected BRCA driver genes. Red bars show cross-cohort correlations, while gray bars show correlations between METABRIC pathway *p*-values and those obtained after permuting gene labels in the METABRIC expression data, suggesting that the reproducible associations are specific to the true pathway gene sets. (B) Transferability of TP53–pathway canonical weights learned from TCGA-BRCA to METABRIC. Boxplots show the distribution, across TP53 pathways, of correlations for the first two pairs of canonical variates for TCGA-BRCA (light gray), METABRIC projected using the canonical weights learned from TCGA-BRCA (red), and shuffled METABRIC controls using these same weights (dark gray). Higher correlations in METABRIC than in shuffled controls support cross-cohort transferability. (C) Recovery of known TP53-associated pathways and gene sets. Values show −log_10_ BH-adjusted p-values for associations of TP53, PIK3CA, and TTN alterations with curated TP53-related gene sets from MSigDB Hallmark and KEGG. TP53 alterations show strong associations, whereas PIK3CA and TTN alterations show weaker associations.

#### PathwayCCA recapitulates known driver-pathway associations in breast cancer

PathwayCCA recovers pathways and literature-curated gene sets associated with specific driver alterations. For example, TP53 alterations are strongly associated with TP53-specific pathways from KEGG [34] and MSigDB Hallmark Pathways [33], as well as curated TP53 target genes (Figure 3C). These relationships are also specific: the associations with known TP53-pathways are weaker for alterations of the driver gene PIK3CA and limited for those of TTN (a highly mutated non-driver gene). In contrast, when applying GSEA on each alteration separately and then integrating via Fisher’s method, we find that the TP53 pathways that are significant for TP53 alterations are also highly significant for TTN and PIK3CA alterations (Figure S4).

We further assess whether PathwayCCA recapitulates previously reported relationships involving multiple breast cancer drivers. In particular, we jointly considered alterations in ATM, CCNE1, BRCA1, BRCA2, and RB1, which have established roles in cell-cycle regulation in breast cancer [4]. The joint multi-omic analysis identified significant relationships with five of six Reactome [35] cell-cycle pathways tested (Figure S5), consistent with the known roles of these genes in cell-cycle checkpoint control and DNA repair.

#### PathwayCCA uncovers diverse pathways associated with BRCA driver gene alterations

Next, we apply PathwayCCA separately to each of the four most recurrently altered driver genes in BRCA, TP53, PIK3CA, CDH1, and KMT2C, testing the alteration profile of each driver against every MSigDB Hallmark pathway [33], with TTN included as a negative control (Figure 4). PathwayCCA finds that TP53 alterations are strongly associated with expected pathways, including several cell-cycle–related pathways such as Mitotic Spindle, E2F Targets, and MYC targets. In addition, TP53 alterations are strongly linked to mTORC1 signaling, which is normally suppressed by wild-type TP53 [36]. Interestingly, TP53 alterations also show strong associations with both glycolytic and oxidative phosphorylation pathways, corroborating an emerging role of TP53 in cellular metabolic reprogramming [37, 38]. PIK3CA alterations are associated with estrogen response pathways, in agreement with prior studies [39]. PIK3CA alterations are also associated with metabolic pathways, including glycolysis and adipogenesis, as well as canonical PI3K–AKT–mTOR signaling. These results are consistent with the central role of PI3K signaling in regulating cellular metabolism and growth [40]. CDH1 alterations show strong associations with pathways that reflect its central role in epithelial cell–cell adhesion, including Apical Junction and Apical Surface. Finally, KMT2C alterations are associated with several pathways previously linked to its chromatin regulatory function, such as Adipogenesis [41] and Bile Acid Metabolism [42]. Notably, we also detect an association between KMT2C alterations and Notch signaling, a central regulator of proliferation that to our knowledge has not been previously linked to KMT2C.

**Figure 4.**
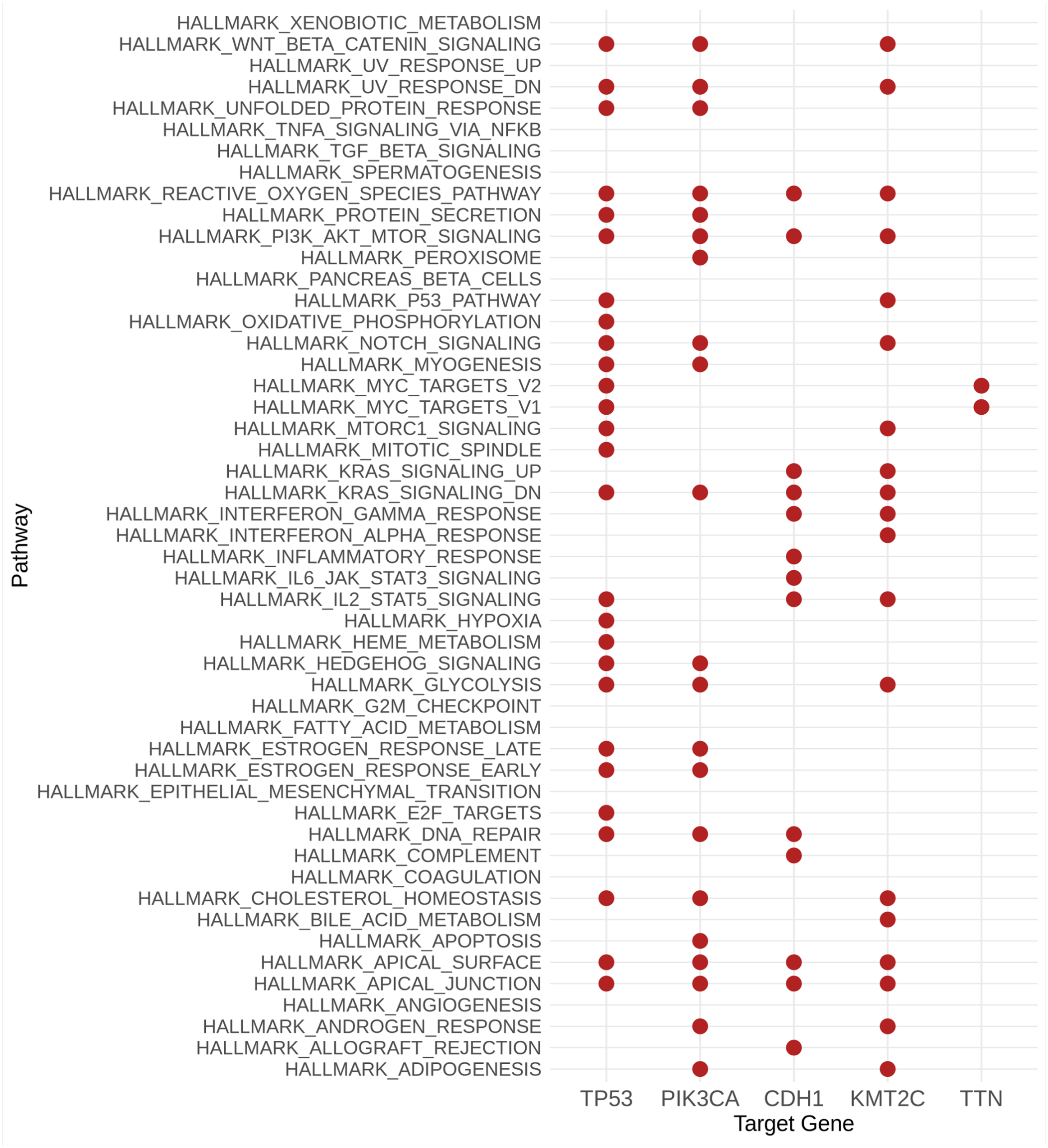
PathwayCCA uncovers driver-pathway associations. Summary of pathway associations across four recurrently altered driver genes in breast cancer, and TTN as a negative control. Each red dot represents a significant gene–pathway pair (BH-adjusted *p ≤* 0.05).

## 4. Discussion and Conclusion

PathwayCCA provides a robust and interpretable framework for quantifying multivariate associations between somatic alterations and pathway-level dysregulation. We develop a group-specific regularized CCA formulation and a resampling-based significance test in order to address fundamental challenges that arise in applying multivariate association methods to high-dimensional cancer genomic data: estimating multivariate relationships in the presence of covariates such as subtype and determining whether an observed driver–pathway association is stronger than expected given the intrinsic structure of the data.

Across diverse simulation settings, including variable pathway sizes, correlated noise, and single- and multi-driver scenarios, PathwayCCA consistently recovers the intended associations. In real data, PathwayCCA demonstrates strong cross-cohort reproducibility across TCGA-BRCA and METABRIC. Validation using known TP53 targets confirms that PathwayCCA selectively identifies curated TP53 regulatory pathways, whereas non-target controls show minimal association. Additional benchmarking using established cell-cycle drivers recovers the expected enrichment of cell-cycle related programs. When applied across all recurrently altered driver genes and cancer hallmark pathways, PathwayCCA reveals coherent clusters of biological activity across multiple alterations. This global analysis of the driver–pathway landscape recovers well-established relationships and nominates additional associations that have received limited prior attention.

Although PathwayCCA captures linear association structure, nonlinear associations may require extensions, for example based on deep CCA [43]. Future work could incorporate richer forms of confounder control, including nonlinear adjustment for structured covariates and explicit correction for batch effects. Extending the framework to additional omic modalities, such as chromatin accessibility, proteomics, and single-cell data, represents another promising direction.

Together, these results demonstrate that PathwayCCA produces interpretable and biologically relevant outputs, recovering established relationships between altered drivers and regulatory pathways while also identifying candidate novel associations. These findings establish PathwayCCA as a useful framework for multivariate association analysis in cancer genomics.

## Abbreviations

CCA: 
GS-RCCA: 
TCGA: 
METABRIC: 
CNA: 

## 5. Conflicts of interest

The authors declare that they have no competing interests.

## 6. Data and Code availability

The data used in this study were obtained from the National Cancer Institute Genomic Data Commons (GDC) data portal and from cBioPortal (METABRIC) [11]. Data acquisition and preprocessing were performed following the procedures described in our previous work [5]. Code availability: https://github.com/Singh-Lab/PathwayCCA.

## 7. Author contributions statement

Y.Z. and M.S. conceived the project and formulated the overall approach. Y.Z. developed the methodology, implemented the algorithms, conducted the experiments, analyzed the results, and wrote the manuscript. S.G. performed data collection and preprocessing, contributed to biological interpretation, and helped edit the paper. Y.H. contributed to theoretical method selection and validation of mathematical derivations. M.S. supervised the project, provided guidance on methodology development and experiment design, and wrote the manuscript. All authors reviewed and approved the final manuscript.

## 8. Acknowledgments

The authors thank the anonymous reviewers for their valuable suggestions. This work is supported in part by funds from NIH grant R01-CA208148 and the Ludwig Institute for Cancer Research, Princeton Branch.

## Notes

https://github.com/Singh-Lab/PathwayCCA

### Competing Interest Statement

The authors have declared no competing interest.

