## Appendix for "PathwayCCA: Jointly Linking Multiomic Alterations in Cancer to Pathway Dysregulation"

### Appendix A Multiomics Data Preprocessing and Representation

We use data from The Cancer Genome Atlas (TCGA), spanning RNA-seq expression, somatic mutations, copy number alterations (CNA), and DNA methylation. After preprocessing, we obtain 705 breast cancer samples including 123 Basal-like, 40 HER2-enriched, 379 Luminal A, 132 Luminal B, and 31 Normal-like samples, based on the PAM50 molecular subtypes. The data processing procedure follows a pipeline similar to that used in the Dyscovr framework [5], and described briefly below.

#### A.1 Gene expression data

Raw RNA-seq read counts were converted to counts-per-million (CPM) using the `edgeR::cpm` function. Lowly expressed genes were filtered using `edgeR::filterByExpr`, requiring a total count of at least 15 and CPM $\geq 10$ in at least 10 samples. The remaining genes were quantile normalized to a standard normal distribution using `sklearn.preprocessing.QuantileTransformer`.

#### A.2 Mutation data

We used somatic mutation counts called from the `MuSE` pipeline provided by the Cancer Genome Atlas Program (TCGA). We retained only nonsynonymous mutations, including missense, nonsense, stop, and splice-site mutations. Hypermutator samples with excessively high mutation rates (defined following [44]) were excluded. Any sample with a nonsynonymous mutation burden greater than 0.001% of the exome (10 mutations per Mb) was considered hypermutated and discarded.

#### A.3 Copy Number Alteration (CNA) data

We obtained gene-level log-transformed copy number values directly from TCGA processed outputs. For each sample, we computed the log of the average copy number across all genes, denoted as the sample-wide CNA burden. To account for global ploidy shifts and inter-sample variability, we centered the CNA values by subtracting the sample's average log copy number from each gene's log CNA value.

#### A.4 DNA methylation data

Level-3 beta values for methylation were imported and averaged across probes per gene. These files have already been processed to include gene-level annotations. Missing or NA values were removed. The resulting gene-level beta values were converted to M-values via the logit transform: $M = \log_2(\beta/(1-\beta))$ [5].

### Appendix B Canonical Correlation Analysis solution and details

#### B.1 CCA solution

Given input matrices $\mathbf{X}$ and $\mathbf{Y}$ that are column-centered, with rows representing samples, Canonical Correlation Analysis (CCA) seeks vectors $\mathbf{a}_i \in \mathbb{R}^p$, $\mathbf{b}_i \in \mathbb{R}^q$ such that:

$$\max_{\mathbf{a}_i,\, \mathbf{b}_i} \quad r_i = \frac{\mathbf{a}_i^\top \boldsymbol{\Sigma}_{XY} \mathbf{b}_i}{\sqrt{\mathbf{a}_i^\top \boldsymbol{\Sigma}_{XX} \mathbf{a}_i}\sqrt{\mathbf{b}_i^\top \boldsymbol{\Sigma}_{YY} \mathbf{b}_i}},$$

where $r_i$ is the $i$th canonical correlation. For $i > 1$, orthogonality constraints are added so that each canonical variate is uncorrelated with earlier variates in the same view.

A joint formulation of CCA seeks matrices $\mathbf{A} \in \mathbb{R}^{p \times k}$, $\mathbf{B} \in \mathbb{R}^{q \times k}$ that define $k$ pairs of canonical directions, $k \leq \min(p, q)$, by solving the following optimization problem:

$$\begin{aligned}
\max_{\mathbf{A},\, \mathbf{B}} \quad & \operatorname{tr}(\mathbf{A}^\top \boldsymbol{\Sigma}_{XY} \mathbf{B}) \\
\text{subject to} \quad & \mathbf{A}^\top \boldsymbol{\Sigma}_{XX} \mathbf{A} = \mathbf{I}_k, \\
& \mathbf{B}^\top \boldsymbol{\Sigma}_{YY} \mathbf{B} = \mathbf{I}_k,
\end{aligned}$$

where tr denotes the trace and the constraints ensure that the canonical variates are uncorrelated within each view and have unit variance.

Assuming positive-definite within-view covariance matrices, a solution is obtained by taking the SVD of the normalized cross-covariance matrix:

$$\mathbf{W} = \boldsymbol{\Sigma}_{XX}^{-1/2} \boldsymbol{\Sigma}_{XY} \boldsymbol{\Sigma}_{YY}^{-1/2}.$$

Write its SVD as: $\mathbf{W} = \mathbf{P}\mathbf{D}\mathbf{Q}^\top$. The canonical weights are:

$$\mathbf{a}_i = \boldsymbol{\Sigma}_{XX}^{-1/2} \mathbf{p}_i, \quad \mathbf{b}_i = \boldsymbol{\Sigma}_{YY}^{-1/2} \mathbf{q}_i.$$

The diagonal entries of $\mathbf{D}$ are the canonical correlations. Canonical variates are $\mathbf{U}_i = \mathbf{X}\mathbf{a}_i$, $\mathbf{V}_i = \mathbf{Y}\mathbf{b}_i$. The squared correlation $\mathrm{Cor}(\mathbf{X}_j, \mathbf{U}_i)^2$ measures the proportion of variance in variable $\mathbf{X}_j$ explained by its linear relationship with canonical variate $i$.

#### B.2 RCCA solution

Regularized CCA (RCCA) reduces overfitting in high dimensional data by adding L2 penalties [10]. It maximizes the regularized association score:

$$r_i = \frac{\mathbf{a}_i^\top \boldsymbol{\Sigma}_{XY} \mathbf{b}_i}{\sqrt{\mathbf{a}_i^\top (\boldsymbol{\Sigma}_{XX} + \lambda_x \mathbf{I}) \mathbf{a}_i}\sqrt{\mathbf{b}_i^\top (\boldsymbol{\Sigma}_{YY} + \lambda_y \mathbf{I}) \mathbf{b}_i}},$$

where $\lambda_x, \lambda_y$ are non-negative regularization hyperparameters. Successive directions are orthogonal under the regularized covariance metrics. Assuming the regularized covariance matrices are positive definite, the solution again proceeds via SVD on the regularized cross-covariance matrix:

$$\mathbf{W} = (\boldsymbol{\Sigma}_{XX} + \lambda_x \mathbf{I})^{-1/2} \boldsymbol{\Sigma}_{XY} (\boldsymbol{\Sigma}_{YY} + \lambda_y \mathbf{I})^{-1/2}.$$

Then

$$\mathbf{r} = RCCA(\mathbf{X}, \mathbf{Y}; \lambda_x, \lambda_y)$$

solves the RCCA and gives the correlation scores of learned dimensions as a vector form in $\mathbf{r}$

#### B.3 GS-RCCA solution

Group-Specific Regularized Canonical Correlation Analysis (GS-RCCA) modifies the standard RCCA framework by allowing for differential shrinkage across pre-defined sets of variables. In our study, the feature matrix $\mathbf{X}$ is partitioned into genomic alterations $\tilde{\mathbf{X}} \in \mathbb{R}^{n \times \tilde{p}}$ and covariates $\mathbf{S} \in \mathbb{R}^{n \times c}$, where $p = \tilde{p} + c$.

The optimization problem for GS-RCCA is formulated as:

$$
\begin{aligned}
\max_{\mathbf{A},\,\mathbf{B}} \quad & \mathrm{tr}(\mathbf{A}^\top \mathbf{\Sigma}_{XY} \mathbf{B}) \\
\text{subject to} \quad & \mathbf{A}^\top (\mathbf{\Sigma}_{XX} + \mathbf{\Lambda}_X) \mathbf{A} = \mathbf{I}_k, \\
& \mathbf{B}^\top (\mathbf{\Sigma}_{YY} + \lambda_y \mathbf{I}_q) \mathbf{B} = \mathbf{I}_k,
\end{aligned}
$$

where the group-specific regularization matrix $\mathbf{\Lambda}_X \in \mathbb{R}^{p \times p}$ is a diagonal block matrix:

$$
\mathbf{\Lambda}_X = \begin{bmatrix} \lambda_x \mathbf{I}_{\tilde{p}} & \mathbf{0} \\ \mathbf{0} & \lambda_s \mathbf{I}_c \end{bmatrix}.
$$

##### B.3.1 Mathematical Solution

To solve the objective, we define the modified (regularized) covariance matrices as:

$$
\widehat{\mathbf{\Sigma}}_{XX} = \mathbf{\Sigma}_{XX} + \mathbf{\Lambda}_X, \quad \widehat{\mathbf{\Sigma}}_{YY} = \mathbf{\Sigma}_{YY} + \lambda_y \mathbf{I}_q.
$$

Similarly, the solution is obtained by computing the Singular Value Decomposition (SVD) of the group-regularized transformed cross-covariance matrix:

$$
\mathbf{W}_G = \widehat{\mathbf{\Sigma}}_{XX}^{-1/2} \mathbf{\Sigma}_{XY} \widehat{\mathbf{\Sigma}}_{YY}^{-1/2}.
$$

Let the SVD be $\mathbf{W}_G = \mathbf{P}\mathbf{D}\mathbf{Q}^\top$. The canonical weights for the $i$th dimension are then derived as:

$$
\mathbf{a}_i = \widehat{\mathbf{\Sigma}}_{XX}^{-1/2} \mathbf{p}_i, \quad \mathbf{b}_i = \widehat{\mathbf{\Sigma}}_{YY}^{-1/2} \mathbf{q}_i,
$$

where $\mathbf{p}_i$ and $\mathbf{q}_i$ are the $i$th columns of $\mathbf{P}$ and $\mathbf{Q}$, respectively. The resulting weight vector $\mathbf{a}_i$ preserves the partition $\mathbf{a}_i = [\mathbf{a}_{\tilde{X},i}^\top, \mathbf{a}_{S,i}^\top]^\top$.

##### B.3.2 Effect of Asymmetric Penalization

By setting $\lambda_s \gg \lambda_x$, the variance in the covariate-related directions of $\widehat{\mathbf{\Sigma}}_{XX}$ is increased. In the inversion $\widehat{\mathbf{\Sigma}}_{XX}^{-1/2}$, this acts to shrink the coefficients in $\mathbf{a}_S$ more aggressively than those in $\mathbf{a}_{\tilde{X}}$. This encourages the learned canonical variates $\mathbf{U}_i = \mathbf{X}\mathbf{a}_i$ to be more strongly driven by the genomic features $\tilde{\mathbf{X}}$. The final regularized association scores are the diagonal elements of $\mathbf{D}$.

### Appendix C GS-RCCA Parameter Tuning via Pareto Frontier

The GS-RCCA model introduces three regularization parameters that must be selected. We will tune two of them: $\lambda_x$, which controls the regularization strength applied to alteration features in $\tilde{\mathbf{X}}$, and $\lambda_y$, which controls the regularization applied to the pathway expression matrix $\mathbf{Y}^{(h)}$. The covariate penalty is set proportionally as $\lambda_s = 1000\,\lambda_x$ in order to strongly constrain the contribution of covariate features relative to molecular alterations.

We tune $\lambda_x$ and $\lambda_y$ jointly using a two–dimensional grid combined with cross-validation and Pareto frontier selection.

#### C.1 Grid construction.

Selecting appropriate regularization parameters for CCA-type models can be challenging because the optimization landscape may contain multiple local optima, particularly in high-dimensional settings. Consequently, using an arbitrarily large search grid can lead to unstable solutions and unnecessary computational cost. Instead, we construct a small but principled search grid centered around scale parameters determined by the dimensionality of the data.

Specifically, we anchor the search grid using the ratios $\sqrt{p/n}$ and $\sqrt{q/n}$, where $p$ and $q$ denote the numbers of features in $\mathbf{X}$ and $\mathbf{Y}$, respectively, and $n$ is the number of samples. These ratios reflect the effective level of regularization typically required in high-dimensional settings.

For $\lambda_x$, we define the anchor value as

$$
\lambda_x^{(0)} = 10^{\mathrm{round}\left(\log_{10}(\sqrt{p/n})\right)} \times 0.1.
$$

and construct a three-point grid

$$
\{0.5\lambda_x^{(0)},\ \lambda_x^{(0)},\ 5\lambda_x^{(0)}\}.
$$

Similarly, for $\lambda_y$ we define

$$
\lambda_y^{(0)} = 10^{\mathrm{round}\left(\log_{10}(\sqrt{q/n})\right)},
$$

and construct a three-point grid

$$
\{0.5\lambda_y^{(0)},\ \lambda_y^{(0)},\ 5\lambda_y^{(0)}\}.
$$

Evaluating all combinations yields a $3 \times 3$ grid of candidate parameter pairs $(\lambda_x, \lambda_y)$.

#### C.2 Cross-validation metrics.

Each candidate pair is evaluated using three-fold cross-validation. For each fold we compute two metrics.

First, we measure generalization performance using the canonical correlation gap between training and testing data:

$$
\mathrm{gap} = \frac{r_{\mathrm{train}} - r_{\mathrm{test}}}{r_{\mathrm{test}}},
$$

where $r_{\mathrm{train}}$ and $r_{\mathrm{test}}$ denote the first canonical correlation obtained on the training and held-out test sets when using the canonical weights learned when using the training set. Smaller values of this gap indicate reduced overfitting.

Second, to evaluate the robustness of the learned canonical components, we measure the stability of the canonical loadings across cross-validation folds. For fold $f$, let $\mathbf{L}_X^{(f)} \in \mathbb{R}^{p \times k}$ and $\mathbf{L}_Y^{(f)} \in \mathbb{R}^{q \times k}$ denote the loading matrices, with entries ${\mathbf{L}_X^{(f)}}_{ji} = \mathrm{Cor}(X_j, U_i)$ and ${\mathbf{L}_Y^{(f)}}_{ji} = \mathrm{Cor}(Y_j, V_i)$. We vectorize these as $\boldsymbol{\ell}_X^{(f)} = \mathrm{vec}(\mathbf{L}_X^{(f)})$ and $\boldsymbol{\ell}_Y^{(f)} = \mathrm{vec}(\mathbf{L}_Y^{(f)})$, and define

$$
S_X = \frac{2}{F(F-1)} \sum_{f<f'} \frac{\boldsymbol{\ell}_X^{(f)\top} \boldsymbol{\ell}_X^{(f')}}{\|\boldsymbol{\ell}_X^{(f)}\|_2 \, \|\boldsymbol{\ell}_X^{(f')}\|_2}
$$

with $S_Y$ defined analogously. The overall stability score is $S = (S_X + S_Y)/2$.

Higher values of $S$ indicate that the canonical loading patterns are more consistent across cross-validation splits.

#### C.3 Pareto frontier selection.

The two metrics represent competing objectives: minimizing overfitting (gap) and maximizing coefficient stability. We therefore identify the Pareto frontier among all candidate $(\lambda_x, \lambda_y)$ pairs, defined as the set of configurations for which no other candidate simultaneously achieves a smaller gap and greater stability.

Among the Pareto-optimal configurations, we select the final parameter pair by minimizing $gap + 1 - S$, there by optimizing by the sum of two metrics. This procedure balances predictive generalization and stability of the canonical directions, yielding robust regularization parameters for the GS-RCCA model.

### Appendix D PathwayCCA Model Interpretation and Correlation Circle Plot Details

#### D.1 CCA correlation circle plot based on the symmetric canonical variate

To interpret and visualize the contribution of individual features to the canonical correlation structure, we employ a correlation circle plot inspired by González *et al.* [30].

In standard CCA, for the $i$-th canonical dimension, the canonical variates are defined as

$$U_i = \mathbf{X}\mathbf{a}_i, \quad V_i = \mathbf{Y}^{(h)}\mathbf{b}_i,$$

where $\mathbf{a}_i \in \mathbb{R}^p$ and $\mathbf{b}_i \in \mathbb{R}^q$ are the canonical weight vectors. The classical canonical loading of a feature quantifies its Pearson correlation with a canonical variate: $\ell_{X_j,U_i} = \mathrm{Cor}(X_j, U_i), \ \ell_{Y_j,V_i} = \mathrm{Cor}(Y_j, V_i)$. The loadings are commonly used as coordinates in canonical correlation circle plots and the squared loadings, $\ell^2_{X_j,U_i}$ and $\ell^2_{Y_j,V_i}$, measure the proportion of variance of each variable explained by the corresponding canonical variate [8, 10].

Following González *et al.* [30], we instead define a symmetric canonical variate $Z_i = U_i + V_i$, so that both data blocks are treated symmetrically. This projection is the most natural in CCA, as $\mathbf{X}$ and $\mathbf{Y}^{(h)}$ enter the model on equal footing. Furthermore, the authors cited that the $Z$ variables are the closest linear combinations to both $\mathbf{X}$ and $\mathbf{Y}$, in the sense that the sum of their squared multiple correlations with each block is maximized.

We compute the loading of each feature onto the first two symmetric canonical variates $\mathbf{Z} = (Z_1, Z_2)$ by forming the two-dimensional loading vectors

$$\boldsymbol{\ell}_{X_j} = \begin{bmatrix} \mathrm{Cor}(X_j, Z_1) \\ \mathrm{Cor}(X_j, Z_2) \end{bmatrix}, \qquad \boldsymbol{\ell}_{Y_j} = \begin{bmatrix} \mathrm{Cor}(Y_j, Z_1) \\ \mathrm{Cor}(Y_j, Z_2) \end{bmatrix},$$

which serve as the symmetric canonical loadings for alteration and gene features, respectively.

The squared Euclidean norms,

$$\|\boldsymbol{\ell}_{X_j}\|_2^2 = \mathrm{Cor}(X_j, Z_1)^2 + \mathrm{Cor}(X_j, Z_2)^2,$$

$$\|\boldsymbol{\ell}_{Y_j}\|_2^2 = \mathrm{Cor}(Y_j, Z_1)^2 + \mathrm{Cor}(Y_j, Z_2)^2,$$

represent the proportion of the variance of each feature explained by the joint canonical structure captured in the first two symmetric canonical variates.

Therefore, in the resulting correlation circle plot, each feature is visualized as a vector in the plane defined by the first two $Z$-axes. The direction and magnitude of each vector indicate the sign and strength of its association with the shared latent components: features near the unit circle boundary are strongly aligned with the joint signal, while those near the origin contribute minimally. We will explain the details in the following sections. This symmetric visualization thus provides an interpretable, low-dimensional summary of the multivariate dependence between molecular and pathway-level features.

#### D.2 Identifying top-contributing genes

To identify the genes within a pathway whose expression contributes most strongly to the canonical structure, we quantify how much of the variation in the block-specific canonical variates $(V_1, \ldots, V_k)$ is explained by each gene. For gene $j$, we define its $k$-dimensional loading vector

$$\boldsymbol{\ell}_{Y_j} = \begin{bmatrix} \mathrm{Cor}(Y_j, V_1) \\ \vdots \\ \mathrm{Cor}(Y_j, V_k) \end{bmatrix} \in \mathbb{R}^k.$$

The contribution score of gene $j$ is then given by the squared Euclidean norm

$$C_j = \|\boldsymbol{\ell}_{Y_j}\|_2^2 = \sum_{i=1}^{k} \mathrm{Cor}(Y_j, V_i)^2,$$

which represents the proportion of joint canonical variation captured by gene $j$. We can rank genes with this score and determine a cutoff ranking to identify top contributors within pathway $h$.

#### D.3 Estimating Gene Expression Regulation Directionality

To characterize how a genomic alteration (e.g., mutation of a driver gene $g$) influences the expression of a pathway gene $j$, we quantify their directional alignment in the shared canonical space. Following the symmetric canonical variate formulation introduced above, we construct for each dimension $i$

$$Z_i = U_i + V_i,$$

and collect them as

$$\mathbf{Z} = [Z_1, \ldots, Z_k].$$

For each alteration feature $g$ (column of $\mathbf{X}$) and gene expression feature $j$ (column of $\mathbf{Y}$), we compute their $k$-dimensional symmetric loading vectors:

$$\boldsymbol{\ell}_{X_g} = \begin{bmatrix} \mathrm{Cor}(X_g, Z_1) \\ \vdots \\ \mathrm{Cor}(X_g, Z_k) \end{bmatrix}, \qquad \boldsymbol{\ell}_{Y_j} = \begin{bmatrix} \mathrm{Cor}(Y_j, Z_1) \\ \vdots \\ \mathrm{Cor}(Y_j, Z_k) \end{bmatrix}.$$

The cosine similarity between these loading vectors

$$\cos_{(g,j)} = \frac{\boldsymbol{\ell}_{X_g}^\top \boldsymbol{\ell}_{Y_j}}{\|\boldsymbol{\ell}_{X_g}\|_2 \, \|\boldsymbol{\ell}_{Y_j}\|_2}$$

summarizes whether the alteration and gene expression move in the same or opposite direction in the symmetric canonical space. A positive cosine value indicates positive association (up-regulation of $j$ in the presence of the alteration), whereas a negative value indicates opposing relationship (down-regulation).

##### D.4 Alteration classifications for genes based on canonical loadings

To systematically characterize gene-level regulatory effects, we compute cosine similarities between each gene's loading vector and those of different alteration types (e.g. mutation, CNA, methylation). Genes with strong alignment to a single alteration type (e.g., cosine similarity $> 0.9$) are interpreted as predominantly regulated by that alteration, whereas moderate alignment with multiple types (e.g., cosine similarity $> 0.35$) suggests convergent or co-occurring regulation. These cosine-based associations provide an interpretable mapping between the multiomic canonical structure and directional effects on gene expression in the symmetric canonical variate.

**A Basic Alteration Classification Strategy.**

In this study we simulated a basic scenario where two alterations may positively or negatively influence a gene's expression. To classify the alteration type, we can use a simple cosine similarity–based cutoff strategy. The logic is as follows:

For each gene $j$, we compute the cosine similarity between its canonical loading and the canonical loadings of the two alterations, say $X_1, X_2$. Denote them as $\cos_{(X_1,j)}$ and $\cos_{(X_2,j)}$.

1. **Positive-alteration effects.** A gene is labeled as having positive effects from $X_1, X_2$ if

   $$\cos_{(X_1,j)} > 0.35 \quad \text{and} \quad \cos_{(X_2,j)} > 0.35,$$

2. **Negative-alteration effects.** Otherwise, a gene might be assigned to the negative effect category

   $$\cos_{(X_1,j)} < -0.35 \quad \text{and} \quad \cos_{(X_2,j)} < -0.35,$$

   but neither similarity exceeds the high-confidence threshold.

3. **No strong alteration-specific signal.** Genes that do not exceed the positive or negative 0.35 similarity threshold for either alteration type are labeled as “No Effect Genes.” Genes that do not have $C_j = \|\boldsymbol{\ell}_{Y_j}\|_2^2 > 0.2$ will also be labeled as “No Effect Genes.” which indicate that they do not contribute strongly to the model and thus do not display strong alteration-specific signal.

One limitation of this cosine-based classification strategy is that it performs poorly when genes have very small or negligible regulatory effects. In such settings, the corresponding canonical loading vectors have low magnitude, which can cause the cosine similarity values to become unstable and lead to unreliable class assignments.

In simulation experiments, however, the true alteration label of each gene is known. This allows us to directly evaluate the classification accuracy by comparing the predicted labels with the ground truth and constructing a confusion matrix. We report performance metrics such as the F1 score for each regulatory category to quantify how well the cosine-based rule recovers the underlying structure under different signal regimes.

#### Appendix E Simulation procedure details

##### E.1 Simulation design details

We design a careful simulation framework that incorporates alteration-driven pathway effects, a noise model that incorporates the correlation structure present in actual TCGA gene expression data [45], and subtype-driven background structure. The simulation proceeds in two stages (Section 2.6.1). First, we generate a null background cohort of $N = 1{,}000$ patients and $g = 10{,}000$ genes in which expression has no direct dependence on alterations once subtype is accounted for. Second, in each benchmark iteration we sample patients from this cohort and add alteration-driven effects to form a paired signal-present dataset. We describe each component below.

**Cancer subtype.** Each simulated sample $i$ is assigned to one of three artificial cancer subtypes $S_i \in \{A, B, C\}$ according to

$$S_i \sim \text{Categorical}(0.5,\ 0.3,\ 0.2).$$

These proportions are chosen to reflect the unbalanced subtype proportions often seen in TCGA cancer types. The subtype labels are encoded as a one-hot matrix $\mathbf{S} \in \mathbb{R}^{N \times 2}$, with subtype C as the reference category.

**Genomic alterations.** To introduce biologically realistic heterogeneity, the mutation probability for the simulated driver gene depends on subtype. For sample $i$, the mutation indicator $\text{Mut}_i$ is generated as

$$\text{Mut}_i \sim \text{Bernoulli}(p_{S_i}),$$

where the subtype-specific probabilities are

$$p_A = 0.45, \quad p_B = 0.20, \quad p_C = 0.10.$$

This design reflects the observation that driver mutations often occur with different frequencies across molecular subtypes in real breast cancers [4].The values chosen are similar to those of BRCA driver gene *PIK3CA* in the luminal and basal subtypes.

To simulate realistic CNA signals, we use empirical CNA values observed for *PIK3CA* in TCGA breast cancer (BRCA) samples. Empirical CNA values are continuous $\log_2$ copy-number ratios for *PIK3CA*, taken from TCGA BRCA as described in Appendix A. Let $\mathcal{C}^{(1)}$ denote the set of CNA values from TCGA samples that harbor a *PIK3CA* mutation and $\mathcal{C}^{(0)}$ denote the CNA values from samples without mutation.

For each simulated sample $i$, the CNA value $C_i$ is generated by sampling from the empirical distribution conditioned on mutation status:

$$C_i = \begin{cases} \text{sample from } \mathcal{C}^{(1)}, & M_i > 0 \\ \text{sample from } \mathcal{C}^{(0)}, & M_i = 0. \end{cases}$$

Sampling is performed with replacement to preserve the empirical CNA distribution while allowing the simulation to generate arbitrary cohort sizes.

**Gene expression noise.** To generate realistic structure in the gene expression data, we model background expression noise using a multivariate normal distribution [45] with covariance estimated directly from TCGA BRCA samples. Specifically, we randomly select $g$ genes from TCGA BRCA samples and compute the empirical covariance matrix $\Sigma_{\text{real}}$ amongst their gene expression levels across the 705 TCGA BRCA samples we consider. This matrix is then modified within the tested pathway, as described below, to give the simulation covariance $\Sigma_{\text{sim}}$. We then generate expression values for each patient $i$ where the noise contribution for the $g$ genes $E_i^{\text{noise}} \in \mathbb{R}^g$ is sampled as $E_i^{\text{noise}} \sim \mathcal{N}(0, \Sigma_{\text{sim}})$.

**Pathway-specific correlation adjustment.** We expect genes within a pathway to have correlated gene expression levels. Thus, for a pathway $h$ of size $q$, we extract the corresponding submatrix $\Sigma^h_{\text{real}} \in \mathbb{R}^{q \times q}$ from the empirical covariance matrix and adjust the correlation amongst its genes. We form an adjusted matrix $\Sigma^h_{\text{adj}}$ by modifying the off-diagonal entries to achieve low- (no adjustment), medium- (sampled from $[0.1, 0.3]$), or high-correlation effects (sampled from $[0.3, 0.5]$). Those target correlations are converted to covariances in the computation. The adjusted pathway covariance is computed as

$$\Sigma^h = (1 - \alpha)\, \Sigma^h_{\text{real}} + \alpha\, \Sigma^h_{\text{adj}}, \qquad \alpha = 0.5,$$

We build $\widetilde{\Sigma}$ by replacing the pathway block of $\Sigma_{\text{real}}$ with $\Sigma^h$ and leaving all other entries, including the covariances between pathway and non-pathway genes, at their empirical values. Because replacing a covariance block can make the full matrix indefinite, we project $\widetilde{\Sigma}$ to the nearest positive semidefinite matrix to get $\Sigma_{\text{sim}}$, from which all $g$ genes are sampled jointly. The simulated data therefore keep the empirical correlations between pathway and background genes while allowing controlled variation in within-pathway correlation.

**Subtype-driven expression shifts.** Inspired by the confounder generation in the simulation by Banerjee et al. [45], we simulate subtype effects to introduce confounder structure both genome-wide and within pathways. For a pathway $h$ of interest, and subtypes $A$, $B$, and $C$, whether gene $j$ is shifted in subtype A or B, each with probability 20%:

$$\text{mask}_A[j] \sim \text{Bernoulli}(0.2), \qquad \text{mask}_B[j] \sim \text{Bernoulli}(0.2).$$

Subtype C does not contribute any expression shift. Effect magnitudes are independently sampled from $\gamma_{jA}, \gamma_{jB} \sim \text{Gamma}(1, \frac{2}{5})$ (shape, scale). The parameter confounder simulation scheme is inspired by that from Banerjee et al. [45]. Subtype $A$ contributes $+\gamma_{jA}$, subtype $B$ contributes $-\gamma_{jB}$, and subtype C contributes 0. For genes not within pathway $h$, we choose to model subtype effect sizes and sign patterns identically but at lower frequencies (5% sparsity). These structured subtype components are added on top of the background noise to create realistic subtype-driven expression variation. Letting $\mathbf{1}[S_i = A]$ be 1 if $S_i = A$ (i.e., sample $i$ is of cancer subtype $A$), and 0 otherwise. Mathematically, we set $E^{\text{subtype}}_{ij} = \mathbf{1}\{S_i = A\}\, \text{mask}_A[j]\gamma_{jA} - \mathbf{1}\{S_i = B\}\, \text{mask}_B[j]\gamma_{jB}.$

**Alteration-driven pathway effects.** We include both simulations without signal from genomic alterations (null) and simulations with signal from genomic alterations (signal-present). In signal-present simulations, for a proportion $\pi = 0.2$ of pathway genes, the effect of mutation and CNA on gene $j$'s expression in patient $i$ is generated as

$$E^{\text{eff}}_{i,j} = \beta_{1,j} Mut_i + \beta_{2,j} CNA_i,$$

where the coefficient magnitudes are drawn independently as $|\beta_{1,j}|, |\beta_{2,j}| \sim \text{Gamma}(4, \frac{1}{10})$ [45] (shape, scale). By design, this distribution has the same mean as the distribution of the confounder effect sizes but a smaller variance. Each responding gene $j$ is then assigned a sign $s_j \in \{-1, +1\}$ with equal probability, shared by its mutation and CNA coefficients: $\beta_{1,j} = s_j\, |\beta_{1,j}|, \beta_{2,j} = s_j\, |\beta_{2,j}|$. Outside the pathway, 5% of genes are randomly designated as off-pathway responders. In null simulations ($\pi = 0$), no alteration effects are applied. Alterations and expression may still be marginally associated through subtype, but there is no direct alteration effect conditional on subtype.

#### E.2 Gene Set Enrichment Analysis (GSEA) procedure for simulation

To benchmark PathwayCCA against a conventional single-omic baseline, we implemented Gene Set Enrichment Analysis (GSEA) using the standard `limma`–`fgsea` workflow in R. All simulations used the same resampling structure and pathway definitions as described in Appendix E.1. In the subtype-aware simulation setting, cancer subtype was explicitly incorporated into the gene-level linear model to control for confounding variation.

**Input and preprocessing.** For each simulation replicate, $n$ patients were resampled with replacement to construct the input matrices

$$\mathbf{X} = \begin{bmatrix} \mathbf{Mut} & \mathbf{CNA} & \mathbf{S} \end{bmatrix}, \qquad \mathbf{Y} = \begin{bmatrix} Y_1 & Y_2 & \cdots & Y_q \end{bmatrix}.$$

where $Y$ contains all 10,000 simulated genes. As in a standard GSEA analysis of real data, every gene is ranked and pathway $h$ is supplied to `fgsea` as a gene set, i.e., a subset of size $q$ of the ranked list. Gene expression values were quantile-normalized across samples using `normalize.quantiles` from the `preprocessCore` package, so that every patient has the same empirical distribution of expression values:

$$\mathbf{Y}_{\text{norm}} = \text{QuantileNormalize}(\mathbf{Y}).$$

**Subtype-adjusted gene-level model.** Each patient was assigned to one of three simulated cancer subtypes $S_j \in \{\text{A}, \text{B}, \text{C}\}$ (Section 2.6.1). To estimate the association between a genomic alteration (CNA or Mutation) and gene expression while controlling for subtype effects, we fit the following linear model gene-by-gene using `limma`:

$$Y_{ij} = \beta_{0,j} + \beta_{\text{Alt},j}\, \text{Alt}_i + \boldsymbol{\beta}^{\top}_{\text{Subtype},j} S_i + \epsilon_{ij},$$

where $\text{Alt}_i$ is the mutation indicator or CNA value of patient $i$, and $S_i \in \{0, 1\}^2$ contains indicators for subtypes A and B (subtype C as reference), as generated by `model.matrix()`. This formulation tests the effect of the alteration after adjusting for subtype-driven differences in baseline expression.

**Ranking and pathway enrichment.** For each alteration, the estimated coefficient $r_j = \hat{\beta}_{\text{Alt},j}$ was used to rank all genes. Each ranked list was supplied to `fgsea` with 1,000 permutations to compute normalized enrichment scores, nominal $p$-values, and BH-adjusted $p_{\text{adj}}$ values.

**Combining alterations.** We note that GSEA is not readily applicable for assessing the joint association of multiple genomic alterations with a pathway, because it is unclear how to construct a single gene ranking from multiple criteria. We therefore use a naïve combination of the `fgsea` p-values. For pathway $h$, the p-values from the mutation and CNA rankings are combined with Fisher's method, $T_h = -2\,(\log p_{h,\text{Mut}} + \log p_{h,\text{CNA}})$, compared to a $\chi^2$ distribution, and BH adjustment is then applied to the combined p-values across the tested pathways. Fisher's method assumes independent p-values, which does not hold here because both rankings use the same patients and mutation, CNA, and subtype are dependent; the combined p-values are therefore anti-conservative. This affects calibration more than ranking, so it has limited impact on the PR-AUC benchmark, but can inflate false positives at a fixed significance threshold (Figure S4).

#### E.3 Baseline CCA models

To isolate the effect of the partial regularization strategy in GS-RCCA, we implemented two baseline CCA models. Both baselines use the same input matrices, preprocessing procedures, gene set resampling test (Section 2.4), and parameter tuning strategy as GS-RCCA. In particular, the regularization parameters $\lambda_x$ and $\lambda_y$ are selected using the same cross-validation and Pareto frontier procedure described in Appendix C. The two baselines differ only in how subtype variables are incorporated.

##### *E.3.1 PathwayCCA (No Differential Subtype Regularization)*

The first baseline includes subtype indicators but does not regularize them differently. It uses the same input as PathwayCCA, $\mathbf{X} = [\tilde{\mathbf{X}}\ \mathbf{S}]$ and $\mathbf{Y}$ (Section 2.2), but sets $\lambda_s = \lambda_x$ in GS-RCCA. This is equivalent to RCCA (Section 2.3.1) on $(\mathbf{X}, \mathbf{Y})$. Subtype indicators are therefore treated as ordinary features, and the comparison with PathwayCCA isolates the effect of differential regularization.

##### *E.3.2 PathwayCCA (No Subtype)*

The second baseline removes subtype indicators entirely and uses only the alteration features $\tilde{\mathbf{X}} \in \mathbb{R}^{n \times \tilde{p}}$ (Section 2.2). It applies RCCA (Section 2.3.1) to $(\tilde{\mathbf{X}}, \mathbf{Y})$. Subtype is omitted from the model fit to both the tested pathway and the random gene sets; the resampling procedure itself is unchanged across experiments. Comparing this baseline with PathwayCCA tests whether explicitly modeling subtype improves the detection of alteration–pathway associations.

### Appendix F Cross-cohort validation with TCGA-BRCA and METABRIC

To assess the reproducibility of PathwayCCA-derived associations across independent breast cancer cohorts, we performed a cross-dataset validation analysis using TCGA-BRCA and METABRIC. Both datasets provide genome-wide profiles of somatic mutations, copy number alterations (CNA), and matched gene expression data for primary breast tumors. DNA methylation data were excluded from the cross-dataset analysis due to distribution differences between the TCGA and METABRIC methylation profiles, which could confound cross-cohort comparisons. Both cohorts were restricted to their shared genes before analysis.

#### F.1 Driver–pathway association analysis in each cohort

For each cohort, we applied the standard PathwayCCA framework to test associations between individual driver gene alterations and pathway-level expression patterns. Specifically, for each driver gene $g$, we used PathwayCCA to quantify the multivariate association between its alteration and cancer subtype profile and the expression matrix of each pathway $h$ from the MSigDB Hallmark gene set collection. Because TCGA-BRCA provides PAM50 subtype annotations while METABRIC includes PAM50 plus an additional claudin-low subtype, a minor inconsistency exists between the subtype definitions across cohorts. To enable cross-cohort model transferability, the claudin-low subtype in METABRIC was grouped with the Basal subtype.

For each driver $g$, this procedure creates a vector of association $p$-values measuring the significance of relationship between the driver and all the tested pathways. To evaluate the reproducibility of pathway associations across cohorts, we compared the rank ordering of pathway significance levels for each driver gene. Specifically, for each driver $g$, we computed the Spearman rank correlation coefficient, $\rho_g$, between its $p$-value vectors from the two datasets. This statistic quantifies the consistency in relative pathway ranking between TCGA and METABRIC. A high $\rho_g$ indicates that pathways most strongly associated with driver $g$ in one cohort tend to be similarly significant in the other.

As a control, we permuted gene labels in the METABRIC expression matrix using a single random permutation, so that each pathway $h$ corresponded to a random gene set of the same size. We reran PathwayCCA on this permuted data and computed the Spearman correlation between the resulting $p$-value vector and that from the original METABRIC data for each driver $g$.

#### F.2 Cross-cohort model transfer validation

To further evaluate the stability and generalizability of canonical relationships discovered by PathwayCCA, we performed a model transfer analysis between TCGA-BRCA and METABRIC. For each driver–pathway pair $(g, h)$, we first fit the GS-RCCA model on the TCGA-BRCA data (subtype variables included):

$$\mathbf{r}_{\mathrm{BRCA}}^{(g,h)} = \text{GS-RCCA}\Big(\mathbf{X}_{\mathrm{BRCA}}^{(g)},\, \mathbf{Y}_{\mathrm{BRCA}}^{(h)};\, \lambda_x,\, \lambda_s,\, \lambda_y\Big)\,,$$

which yields canonical weight vectors $\mathbf{a}^{(g,h)}$ and $\mathbf{b}^{(g,h)}$ along with their corresponding canonical correlation scores $\mathbf{r}_{\mathrm{BRCA}}^{(g,h)}$. The first canonical variates are given by

$$u_{\mathrm{BRCA}}^{(g,h)} = \mathbf{X}_{\mathrm{BRCA}}^{(g)}\mathbf{a}^{(g,h)}, \quad v_{\mathrm{BRCA}}^{(g,h)} = \mathbf{Y}_{\mathrm{BRCA}}^{(h)}\mathbf{b}^{(g,h)},$$

representing the regularized linear projections of the alteration and pathway expression spaces in TCGA-BRCA.

To assess model transferability, we applied the same learned coefficients $(\mathbf{a}^{(g,h)}, \mathbf{b}^{(g,h)})$ to the corresponding data matrices from METABRIC:

$$r_{\mathrm{transfer}}^{(g,h)} = \mathrm{corr}\Big(\mathbf{X}_{\mathrm{MET}}^{(g)}\mathbf{a}^{(g,h)},\, \mathbf{Y}_{\mathrm{MET}}^{(h)}\mathbf{b}^{(g,h)}\Big)\,.$$

For the weights to be applicable, the METABRIC input matrices were constructed with the same features in the same order, the same alteration definitions and scaling, the same expression transformation, and the same subtype coding as in TCGA-BRCA, with claudin-low grouped with Basal (Section F.1). This transferred canonical correlation quantifies how well the canonical relationship identified in TCGA-BRCA persists in the independent METABRIC cohort. As a baseline, for each $(g, h)$ pair we randomly permuted the samples of $\mathbf{Y}_{\mathrm{MET}}^{(h)}$ relative to $\mathbf{X}_{\mathrm{MET}}^{(g)}$, breaking the patient-level pairing between alterations and expression, and recomputed $r_{\mathrm{transfer,null}}^{(g,h)}$ using the same TCGA-derived weights. Because the shuffle is across all patients, it also breaks the subtype–expression pairing, so the transferred correlation may partly reflect subtype structure shared between cohorts. Comparing $r_{\mathrm{transfer}}^{(g,h)}$ against this shuffled control tests whether the cross-cohort correlation exceeds what would be expected by chance.

This analysis directly evaluates whether the canonical mappings learned by PathwayCCA capture reproducible biological associations rather than cohort-specific noise.

### Appendix G Supplementary Figures

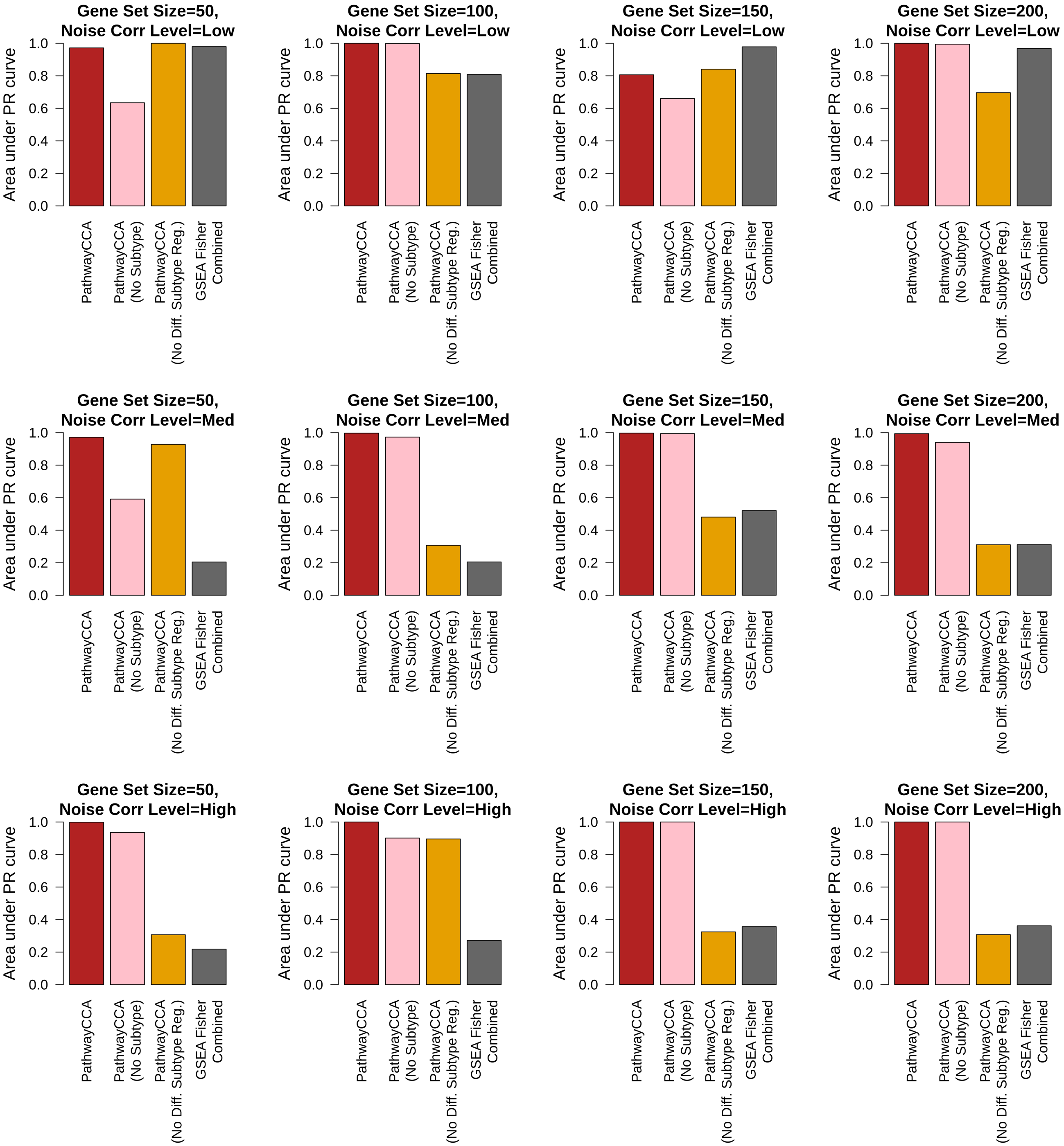


**Figure S1** Simulation Details Comparing PathwayCCA and Baseline GSEA Methods without Subtype-Adjusted Settings. Precision-recall curves across simulation conditions varying by pathway size and within-pathway noise correlation level. PathwayCCA (red) consistently achieves higher PR AUC scores than GSEA baselines(gray) for pathways with medium or high noise correlation. PathwayCCA (red) also mostly achieves higher PR AUC scores than PathwayCCA control without differential subtype regularization. PathwayCCA (red) produces slightly higher PR AUC scores than PathwayCCA control without subtype variable consideration in most simulation conditions.

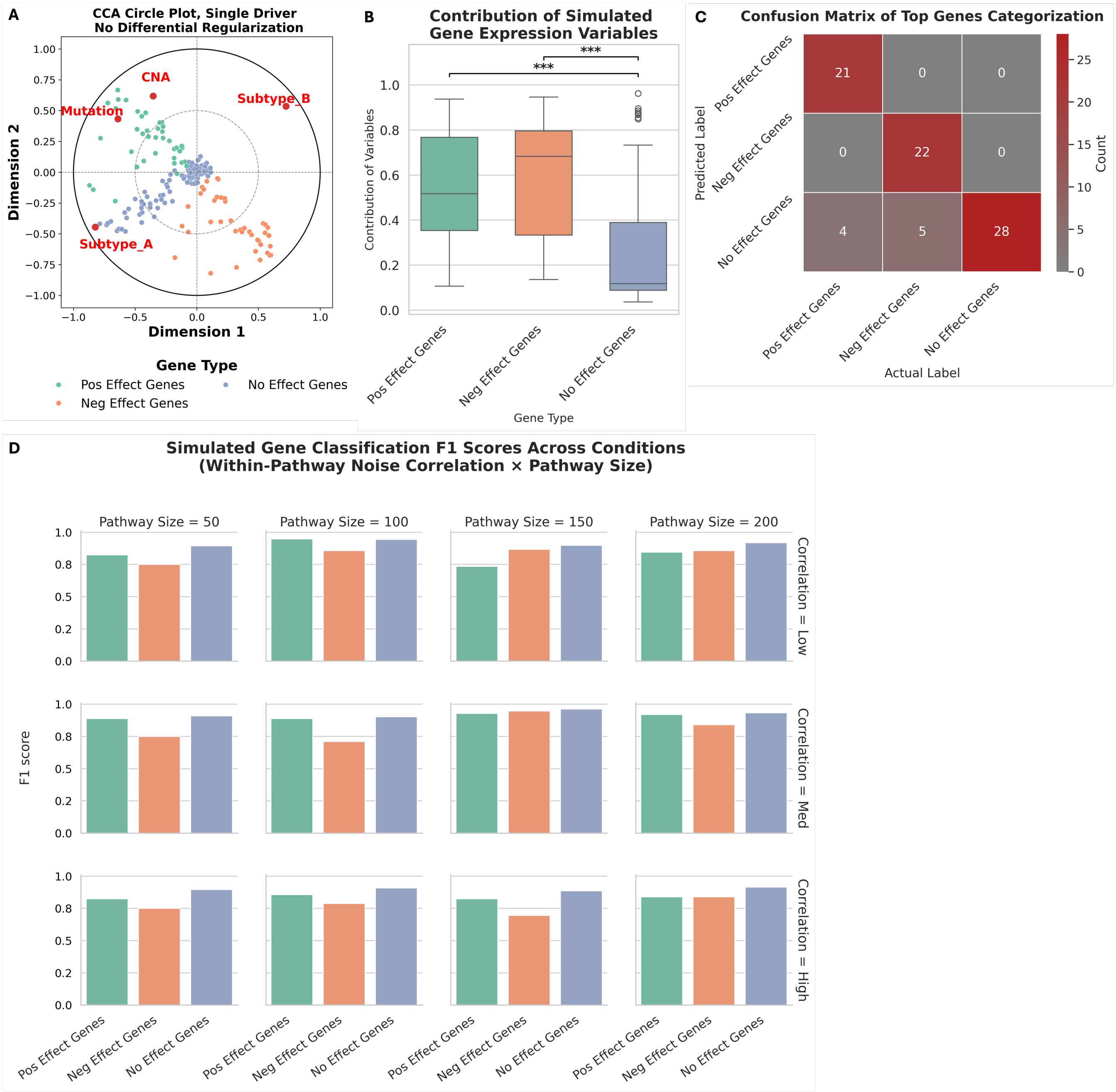


**Figure S2 Gene-Level Contribution and Driver-Type Classification in Simulated Data Correlation Circle Plot** (A) Variable circle plot from PathwayCCA without differential subtype regularization under the same simulation condition as in Figure 2B. Subtype indicators exhibit large radial magnitudes and disperse away from the center, indicating a strong influence of subtype on the identified association. (B) Distribution of contribution scores (sum of squared canonical loadings) from the CCA correlation circle plot in Figure 2B. Genes with simulated positive or negative regulatory effects show markedly higher contributions compared with genes with no simulated effects. (C) Gene-level driver-type categorization in the same example: each top contributing gene is assigned to the alteration class based on cosine similarity of canonical loadings as described in Appendix D.4. The confusion matrix summarizes agreement between predicted categories and ground-truth labels. (D) Gene-level classification performance across all simulation settings. For each gene class, F1 scores are aggregated across pathway sizes and within pathway noise correlation strengths. Cosine-similarity–based categorization robustly recovers the predominant regulatory driver across diverse simulation regimes.

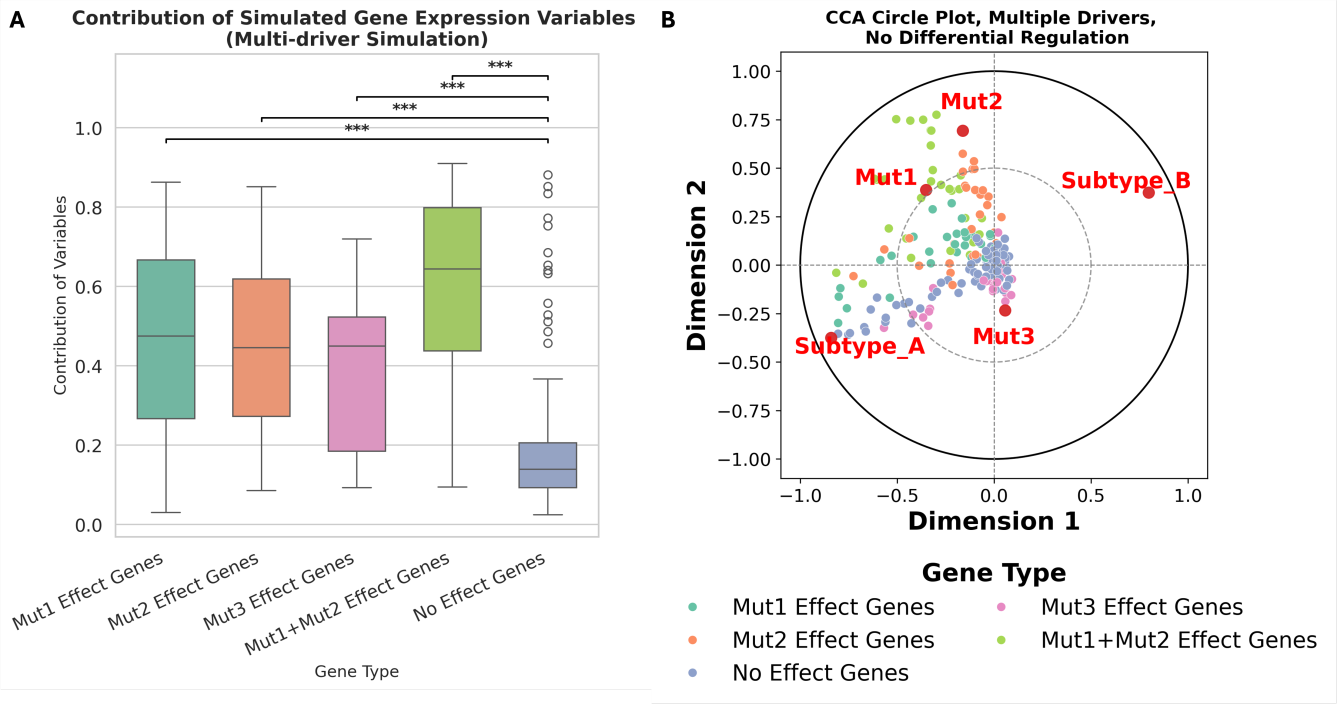


**Figure S3 PathwayCCA Variable Correlation Circle Plot in Multi-Driver Simulation Conditions** (A) Distribution of contribution scores (sum of squared canonical loadings) from the multi-driver simulation CCA correlation circle plot in Figure 2C. Genes with simulated regulatory effects from various simulated driver mutations show markedly higher contributions compared with genes with no simulated effects. (B) Variable circle plot from PathwayCCA without differential subtype regularization under the multi-driver simulation (Figure 2C) when subtype variables influence regulation direction. Subtype A leads to positive gene expression responses and Subtype B leads to negative responses. Subtype indicators exhibit large radial magnitudes and disperse away from the center, indicating a strong influence of subtype on the identified association.

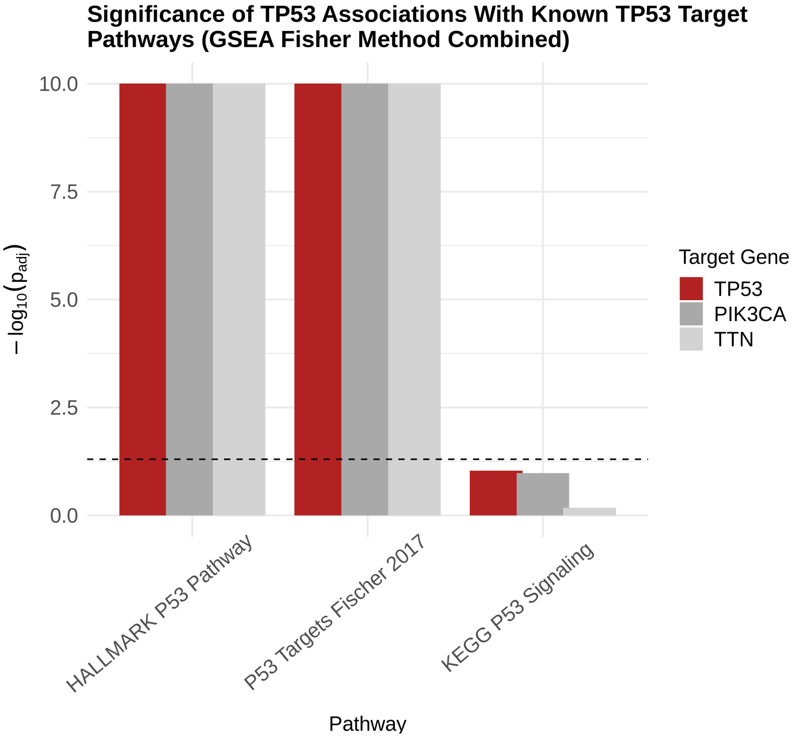


**Figure S4 Baseline multi-omic association using GSEA and Fisher's method.** Combined $-\log_{10}(\text{adjusted } p\text{-values})$ for associations between genomic alterations and TP53-related pathways. While the true driver TP53 (red) shows high significance, the large passenger gene TTN (light gray) exhibits substantial false positive enrichment, reaching the significance ceiling ($p_{adj} \leq 10^{-10}$) in core pathways such as P53 Targets and Cell Cycle. Dashed horizontal line indicates the $p_{adj} = 0.05$ threshold. This benchmark illustrates the susceptibility of naïve aggregation methods to potentially correlated gene sets.

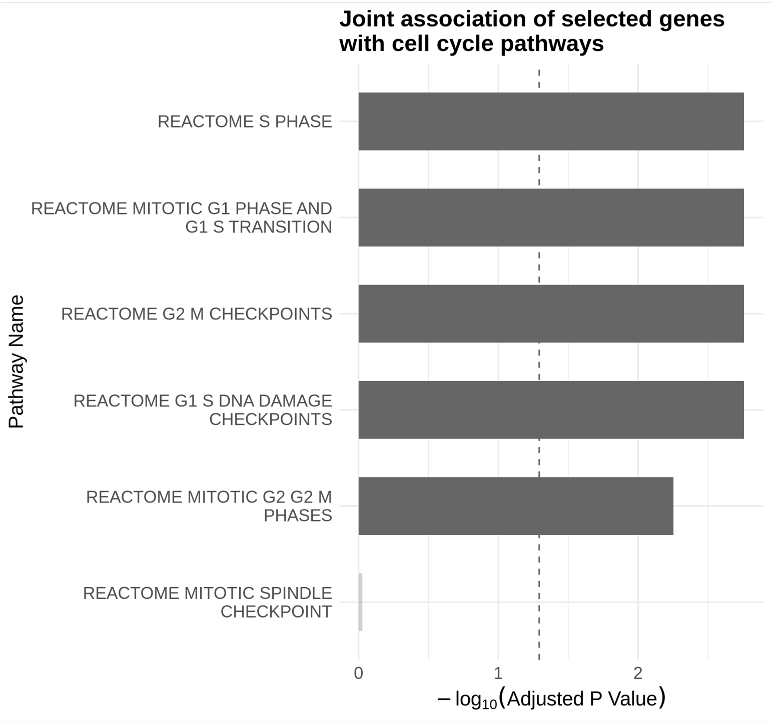


**Figure S5 Joint multi-driver analysis recovers established cell-cycle pathway relationships.** PathwayCCA jointly analyzed multi-omic alterations in five literature-curated cell-cycle drivers (ATM, CCNE1, BRCA1, BRCA2, and RB1) against Reactome cell-cycle pathways. Bars show $-\log_{10}$ BH-adjusted resampling $p$-values and the dashed line marks $p_{\text{adj}} = 0.05$. Four pathways reached the smallest $p$-value attainable with 1,001 resamples.
